# Two novel marafiviruses and a divergent waikavirus associated with yerba mate (*Ilex paraguariensis*)

**DOI:** 10.64898/2026.12.03.771072

**Authors:** Andres G. Jacquat, Cristobal Simioni, Patricia Aguilera, Nicolas Bejerman, Mauro Grabiele, Humberto Debat

## Abstract

Yerba mate (*Ilex paraguariensis* St. Hil.) is an economically and culturally important tree crop of southern South America whose virome is still poorly understood: only four viruses are known, and none has a positive-sense RNA genome. A metagenomic survey of yerba mate roots, yielded three novel positive-sense RNA viruses whose host is most parsimoniously *I. paraguariensis*. Two belong to the genus *Marafivirus* (family *Tymoviridae*): yerba mate-associated marafivirus 1 (YmaMV-1; 6,695 nt) and marafivirus 2 (YmaMV-2; 7,164 nt), each encoding a replication polyprotein with the canonical tymovirid domains, a 3′-proximal coat-protein cistron and a conserved marafibox. The third, yerba mate-associated waikavirus (YmaWV; 11,215 nt), is a highly divergent member of the genus *Waikavirus* (family *Secoviridae*) whose 3,516-aa polyprotein is predicted to yield a leader peptide, three coat proteins and the replication module. All three fall below the species demarcation criteria of their families. Conservation profiling identifies the RdRp as the most constrained domain in all three genomes, and the coat proteins adopt jelly-roll folds compatible with T=3 and pseudo-T=3 particles of approximately 32 nm. Both marafiviruses encode in-frame start codons specifying long and short carboxy-co-terminal coat proteins corresponding to CP1 and CP2. YmaWV was detected in ten public sequencing runs representing eight BioSamples, from two studies in two Argentine provinces two years apart, exclusively in *I. paraguariensis*; one library carried a mixed infection by all three viruses, with marafivirus field isolates segregating as intra-host populations under purifying selection. Together, these results expand the known *I. paraguariensis* virome to include positive-sense RNA viruses and establish a genomic baseline for downstream biological characterization and phytosanitary monitoring.

## Introduction

Yerba mate *(Ilex paraguariensis* St. Hil., *Aquifoliaceae*) is a perennial tree cultivated across north-eastern Argentina, southern Brazil and Paraguay, where its leaves are processed into an infusion consumed daily by tens of millions of people. Notwithstanding its economic weight and the intensity with which its phytochemistry has been studied, the viruses of this crop remain almost unknown.

Four viruses of yerba mate have been described, all from Argentina. The first virus reported from this host was yerba mate endornavirus, a persistent (latent) member of the family *Endornaviridae* with a linear double-stranded (ds) RNA genome of 13,954 nt encoding a single large polyprotein with UDP-glucose glycosyltransferase, capsular-polysaccharide-synthesis and RNA-dependent RNA polymerase (RdRp) domains, and, like other endornaviruses, lacking a capsid and transmitted vertically without an acute infection phenotype [**1**]. Three further viruses were characterized subsequently. Yerba mate chlorosis-associated virus (YmCaV) is a cytorhabdovirus of 12,876 nt recovered from plants displaying chlorotic linear patterns, chlorotic rings and vein yellowing, and confirmed by the observation of rhabdovirus-like particles in the cytoplasm of infected cells [**2**]. Yerba mate-associated circular DNA virus (YMaCV) is a 2,707-nt circular simple strand (ss) DNA virus whose replication-associated and coat proteins (CP) are only remotely related to those of mastreviruses [**3**]. Yerba mate virus A (YmVA) is a second, distinct cytorhabdovirus of 14,961 nt whose eight open reading frames include two novel accessory genes, marking a divergent lineage within the genus [**4**]. The known yerba mate virome therefore comprises a latent endornavirus, two negative-sense (-) RNA cytorhabdoviruses and a circular DNA virus; no positive-sense (+) ssRNA virus, the group that dominates the plant virosphere, has been reported from this host.

Two families of (+)ssRNA plant viruses are particularly well represented in woody and perennial crops. The *Tymoviridae* comprise isometric viruses whose monopartite genomes of 6.0–7.5 kb encode a replication polyprotein and a CP translated from a 3′-co-terminal subgenomic RNA. In the genus *Marafivirus*, synthesis of this subgenomic RNA is directed by the marafibox, a conserved 16-nt promoter element, and the CP is produced as two carboxy-co-terminal species: in maize rayado fino virus (MRFV), the larger CP1 carries an in-frame N-terminal extension relative to CP2, expression of CP2 is driven from a second start codon on the subgenomic RNA, and mutants depleted in CP1 remain systemically infectious and assemble virus-like particles but lose leafhopper transmissibility, establishing CP1 as a determinant of vector transmission [**5**]. The genus continues to expand into new hosts, as illustrated by Leptochloa chinensis marafivirus, defined as a new species on the basis of 68% CP identity to its closest relative and a canonical 16-nt marafibox [**6**], and the related genus *Maculavirus* has recently been extended to Prunus [**7**].

The *Secoviridae* (order *Picornavirales*) comprise plant viruses with icosahedral virions and genomes that are bipartite in most genera but monopartite in the genus *Waikavirus,* whose members encode a single polyprotein processed into three coat proteins and a replication module. Waikaviruses include the economically important rice tungro spherical virus (RTSV) and maize chlorotic dwarf virus, and the genus has grown rapidly through high-throughput sequencing. A phloem-limited, psyllid-transmitted waikavirus of carrot, whose three CP were resolved by mass spectrometry, clusters with persimmon waikavirus and actinidia yellowing virus 1 **[8]**; lettuce waikavirus 1 was described from mixed infections in France [**9**]; red clover-associated virus 1 [**10**] and a tentative waikavirus of sweetbriar rose [**11**] were reported as putative members. Highly divergent secovirids that fall below formal demarcation thresholds are now routinely recovered and provisionally classified as unclassified secovirids, as with Poaceae Liège virus 1, which shares only 41% protease–polymerase and 26% coat-protein identity with waikaviruses [**12**].

In parallel, systematic mining of public sequence archives has become a principal engine of virus discovery, expanding the known RNA virosphere by roughly an order of magnitude **[13]**, and archived data increasingly serve not only to detect viruses but to establish their distribution and to recover isolates that can be confirmed in original biological material [**14**].

Here we report two marafiviruses and a divergent waikavirus associated with yerba mate, the first (+) ssRNA viruses described from this host, recovered from a root metatranscriptome and characterized in genome organization, coat-protein architecture and capsid structure, phylogenetic placement, evolutionary constraint and recombination. Because the viruses were discovered by metagenomics, we then examine the composition of the source library itself: the plant, viral, fungal and bacterial fractions together, and the distribution of the viruses across additional public datasets, provide the ecological and host context that supports their attribution to *I. paraguariensis* and establishes their prevalence, mixed infection and field diversity.

## Materials and methods

### Metagenomic discovery library and taxonomic profiling

The three putative viruses were recovered from a whole-root RNA-seq library of a two-year-old *I. paraguariensis* plant (cultivar SI-49, control treatment, Corrientes, Argentina; BioSample SAMN34331872, run SRR24273720). Quality-trimmed reads were processed with the CZ ID (formerly IDseq) metagenomic pipeline **[15]**, which performs host and quality filtering, alignment of reads to the NCBI nucleotide (NT) and non-redundant protein (NR) databases, de novo assembly of non-host reads and re-alignment of contigs, reporting per-taxon reads per million (rPM), read and contig counts, mean percent identity, alignment length and E-value separately for NT and NR. Per-compartment and per-taxon assembly and alignment metrics for the non-host fraction, including assembled-contig counts, are given in Table S15. Downstream classification was performed in R v4.3.3 with the tidyverse, viridis and ggrepel. Special CZ ID bins lacking a genuine taxonomic identity were removed, full NCBI lineages were reconstructed for every taxon from a local taxonomy snapshot, and each viral taxon was assigned a Baltimore genome class and a plant-virus-oriented lineage group. Because most viral taxa were supported by protein evidence only, best-of-NT/NR fields (identity, reads, rPM, contigs, alignment length, most significant E-value) were computed per taxon. Every eukaryotic taxon was assigned an ecological role (Ilex/target host; other plant; root-associated fungi; soil fauna; other eukaryote); root fungi were assigned a functional guild by genus, and bacteria summarized at phylum level. Host attribution was assessed from the joint distribution of read support and nucleotide identity to the closest reference, on the reasoning that a genuine source organism aligns to a close reference at high identity whereas reads cross-matching distant references form a broad lower-identity cloud; a 94% nucleotide-identity threshold delimited genuine matches. As the survey comprised a single library, no background enrichment model was computed, and confidence was framed on read support, identity, alignment length, E-value, NT/NR concordance and assembled-contig number.

### Viral sequences and reference datasets

The putative (near/complete) genomes of three new viruses reported in this study (YmaMV-1, YmaMV-2 and YmaWV), and their conceptual polyprotein and coat-protein translations, were obtained by high-throughput sequencing of *I. paraguariensis*. Reference genomes and proteomes were retrieved from NCBI Nucleotide and Protein using the Entrez Programming Utilities. The marafivirus reference panel comprised all classified Marafivirus species together with representatives of Tymovirus and Maculavirus and unclassified marafivirus-like viruses, with turnip yellow mosaic virus as outgroup; the waikavirus panel comprised all Waikavirus RefSeq genomes with parsnip yellow fleck virus (Sequivirus) as outgroup. The RTSV RefSeq record (NC_001632), which carries a curated mature-peptide annotation, served as the annotation reference for YmaWV. Genus assignments follow NCBI Taxonomy. A genome-scale host reference for codon-usage analysis comprised 2,686 quality-filtered coding sequences (967,893 codons) from the annotated *I. paraguariensis* assembly (BioProject PRJEB65927); coding sequences of *Vitis vinifera, Citrus sinensis, Prunus persica* and *Medicago sativa* were retrieved as comparison hosts.

### Genome annotation and domain identification

Open reading frames (ORFs) were identified by six-frame translation and matched to the supplied polyproteins; untranslated regions and base composition were determined with Biopython v1.87. Because the termini of genomes assembled from high-throughput sequencing reads are tentative and frequently incomplete, all terminal features are reported as properties of the assembly rather than of the genome, and were not used to exclude elements from the viruses themselves. For YmaWV, the assembled sequence was additionally screened in all three forward frames for ORFs of at least 40 codons downstream of and overlapping the 3′ end of ORF1, the position occupied by the small ORFs of other waikaviruses. Conserved domains were identified by NCBI CD-Search (RPS-BLAST against the Conserved Domain Database, CDD v3.22, comprising 71,136 models in the default search set) with composition-based statistics and an E-value threshold of 0.01, retrieving the representative hit set. Catalytic motifs were located independently by pattern search and required to fall within the corresponding CD-Search domains before the assignment was accepted.

Mature peptides of the YmaWV polyprotein were assigned by transferring the curated mature-peptide boundaries of the RTSV polyprotein (NC_001632) through the MAFFT v7.505 (--auto) polyprotein alignment. The VPg was placed at the helicase–protease junction by inference from the canonical *Secoviridae* domain order and is reported as such. The marafibox was located in each marafivirus genome by alignment with the marafibox elements of reference marafiviruses. Candidate CP start codons were identified by scanning for in-frame AUG codons upstream of the CP termination codon and recording their positions relative to the marafibox.

### Alignment, phylogenetic analysis and pairwise identity

Amino-acid sequences were aligned with MAFFT v7.505 (--auto). Maximum-likelihood phylogenies were inferred with FastTree v2.1.11 **[16]** under the LG model with gamma-distributed rate heterogeneity, with Shimodaira–Hasegawa-like (SH-like) local support, and rooted on the designated outgroup. Pairwise amino-acid identities were computed from the alignments over gapless columns, for the complete polyprotein and coat protein in the marafiviruses, and for the complete polyprotein and, separately, the protease–polymerase and coat-protein modules used in *Secoviridae* species demarcation in YmaWV.

### Composition and codon-usage analyses

Nucleotide composition, GC content at each codon position, relative synonymous codon usage (RSCU), the effective number of codons (ENC), and dinucleotide odds ratios were determined for each viral coding sequence, host and comparison host, using the genome-scale Ilex paraguariensis reference described above (2,686 quality-filtered coding sequences, 967,893 codons; BioProject PRJEB65927). Coding sequences shorter than 100 codons, and those carrying internal stop codons or ambiguous bases, were discarded; entities contributing fewer than 400 codons in total were then excluded from all codon-usage analyses. The full inventory of coding sequences analysed, with codon counts, categories and sources, is given in Table S17. RSCU vectors over synonymously degenerate codons were subjected to principal-component analysis on the correlation matrix. Departure from mutational expectation was assessed against the Wright neutral curve on the ENC–GC3s plane and by regression of GC12 on GC3 across the viral set [**17**].

### Structure prediction, structural search and capsid modelling

Coat-protein structures, and, for YmaWV, CP1, CP2 and CP3 individually, were predicted with ESMFold through the ESM Atlas API **[18]**, which returns per-residue predicted Local Distance Difference Test (pLDDT) confidence [**19**], reported here on a 0–1 scale. The comparison structures used for superposition, including those of rice tungro spherical virus, camellia virus A, citrus sudden death-associated virus and oat blue dwarf virus, are ESMFold predictions generated in the same way rather than experimental structures, so all superpositions reported here are model-to-model comparisons. Per-model mean pLDDT and the proportion of low-confidence residues are given in Table S19. Secondary structure was assigned and structural superpositions computed in PyMOL v3.2.0 (Schrödinger, LLC) using the Combinatorial Extension (CE) algorithm [**20**]. The YmaWV CP3 model was searched against the PDB100 database with the Foldseek **[21]** search server in 3Di+AA mode.

Pseudo-atomic capsids were built by template superposition and icosahedral expansion. The YmaMV-2 coat protein was superposed onto each of the three quasi-equivalent chains of the turnip yellow mosaic virus capsid (PDB 1AUY) and the resulting asymmetric unit expanded with the 60 deposited biological-assembly operators, yielding a 180-subunit T=3 particle. The three YmaWV coat proteins were superposed onto the three jelly-roll domains of the cowpea mosaic virus protomer (PDB 1NY7), the Small protein and the two domains of the Large protein, with the coat-protein-to-position assignment taken as the permutation minimizing total RMSD, and expanded identically to yield a pseudo-T=3 particle. Particle diameters were derived from the radial distribution of atoms about the centroid. These are template-based models and are reported as such.

### Recombination screening

Recombination was screened by sliding-window amino-acid identity of each query to every reference in the polyprotein alignment (200-residue window, 25-residue step, gapless columns), recording the best-matching reference per window; the scan was implemented in Python 3 with Biopython v1.87. Recombination was assessed as the presence of a spatially coherent, block-wise switch of the best-matching reference to a phylogenetically distant donor, as distinct from stochastic fluctuation among near-equidistant relatives.

### Selection and conservation

Codon alignments were generated by threading coding sequences onto the amino-acid alignments, and dN and dS estimated by the Nei–Gojobori method (Biopython v1.87, cal_dn_ds, NG86) for each domain against the closest relative. Because dS was saturated in every comparison, selective constraint was quantified from per-column conservation, computed as 1 − H/H_max, where H is the Shannon entropy of amino acids over non-gapped residues and H_max the maximum attainable entropy given the number of sequences; columns with fewer than three residues were excluded. Conservation was mapped to query residues, smoothed over a 51-residue window, averaged per domain, and written into the B-factor column of the ESMFold models for rendering.

### RNA secondary structure

Minimum free energy (MFE) structures of the YmaWV 5′ and 3′ untranslated regions and of the RTSV 5′ UTR were computed with ViennaRNA v2.7.2 at 37 °C under the default Turner model [**22**]. Stability was normalized as MFE per nucleotide **[17]**, and the significance of folding assessed by comparison with 50 mononucleotide-shuffled sequences of identical composition.

### Detection in public sequence data

Distribution was assessed with Logan, a k-mer index of assembled SRA contigs and unitigs, queried through the Logan Search interface [**23**]. As the interface accepts queries of up to 2,500 nt, each marafivirus genome was partitioned into three non-overlapping chunks and submitted separately, allowing detection to be resolved by genome position; YmaWV was queried directly. Hits were exported with k-mer coverage, estimated average nucleotide identity, project and sample accessions, host, tissue, coordinates and sequencing centre, and mapped with cartopy v0.25.0. The complete run metadata returned by the search are given in Table S16.

### Read recovery, mapping, consensus and variant analysis

Reads of run SRR3584954 (BioProject PRJNA315513) were interrogated by two independent routes: the six marafivirus chunk queries were searched against the run with NCBI SRA BLAST (blastn) and all matching reads exported; and paired FASTQ files were streamed from the European Nucleotide Archive and filtered against the canonical 21-mer set of the marafivirus genomes on both strands. Reads from both routes were pooled, deduplicated and mapped to a two-sequence reference (YmaMV-1, YmaMV-2) with minimap2 v2.31 via mappy. Because the field isolates are appreciably divergent from the reference genomes, default 21-nt minimizer seeding failed to place a subset of reads independently confirmed as viral by BLAST; seeding was therefore relaxed (k = 11, w = 5) for coverage reconstruction, which placed all reads, with each read assigned to the virus giving the higher-scoring alignment.

Variants were called from a deliberately more conservative placement, retaining only reads whose best alignment exceeded 93% identity and exceeded the best alignment to the other virus by at least 15 aligned bases. Fixed consensus divergence was called at depth ≥3 with the majority allele at ≥70% frequency. Intra-host polymorphism was called at depth ≥8 with a minor allele supported by ≥3 reads at ≥15% frequency and significant against a per-base error rate of 0.5% by a one-sided binomial test (P < 0.001). Variants were annotated for coding effect by substitution into the reference codon, and transition/transversion and pN/pS ratios computed per class. Nucleotide diversity was estimated over sites at depth ≥8 after collapsing sub-threshold alleles, which are dominated by sequencing error at these depths. Consensus sequences were called at depth ≥2 and are reported as partial genomes.

### Graphics

Statistical graphics were produced in R v4.3.3 with ggplot2 v3.4.4, patchwork v1.2.0, ggrepel and viridis v0.6.5, and exported at 300 dpi and as vector PDF. Molecular graphics were rendered in PyMOL v3.2.0. Analyses in Python v3.11 used NumPy v2.4.4, pandas v3.0.2 and SciPy v1.17.1.

### Coat-protein physicochemical analysis

Physicochemical properties of the marafivirus coat proteins were computed with the ProteinAnalysis (ProtParam) module of Biopython v1.87: molecular weight, the theoretical isoelectric point, the instability index of Guruprasad et al. and the grand average of hydropathy (GRAVY) on the Kyte–Doolittle scale; proline and serine-plus-threonine contents were taken as mole fractions. Disorder-promoting content was computed as the summed mole fraction of the disorder-promoting residues A, D, E, K, P, Q, R, S and T. The panel comprised the nine annotated marafivirus coat proteins listed in Table S18, which gives the underlying values.

### Sequence logo

The marafibox logo was built from the 16-nt elements of the marafivirus set aligned with MAFFT v7.505 (--auto) and rendered with Logomaker v0.8 as information content in bits, with the small-sample correction applied for the number of sequences in the alignment.

### Evidence ranking of viral taxa

For the evidence summary of Figure 13, viral taxa detected in the discovery library were ranked by reads per million (rPM) and the twenty highest retained, ties broken by raw read count. The six metrics shown (rPM, read count, assembled-contig count, protein identity to the closest reference, alignment length and −log10 E-value) are plotted as their own values; the shading of each cell encodes the rank of that value within its own column, so that metrics on different scales are comparable across rows.

## Results

### Three novel putative viruses in yerba mate: functional and structural annotation and the coat-protein expression strategy

A metatranscriptomic survey of yerba mate roots yielded three previously undescribed putative +ssRNA viruses. Two are members of the family *Tymoviridae*, genus *Marafivirus*, and are tentatively named yerba mate-associated marafivirus 1 (YmaMV-1) and 2 (YmaMV-2); the third is a highly divergent member of the family *Secoviridae*, genus *Waikavirus*, tentatively named yerba mate-associated waikavirus (YmaWV). Each was recovered as a complete or near-complete genome; as with any assembly derived from high-throughput sequencing, the genome termini are tentative and may be incomplete.

The two marafiviruses have monopartite (+)ssRNA genomes of 6,695 and 7,164 nt with the canonical tymovirid organization (**Fig. 1A**; **Table 1**). A single large ORF encodes a replication polyprotein of 1,906 and 1,966 aa, respectively, in which conserved-domain search resolves, in amino-to-carboxy order, a methyltransferase, a papain-like protease, a superfamily-1 helicase and an RdRp, each carrying its catalytic motifs in the expected spacing (**Fig. 1B**; **Tables S1, S2**). A CP cistron occupies the 3′ region of each genome, overlapping the 3′ terminus of the polyprotein ORF in YmaMV-1, and a conserved marafibox, the 16-nt promoter directing CP subgenomic-RNA synthesis in marafiviruses, precedes the CP region in both (at nt 5756 in YmaMV-1 and nt 6054 in YmaMV-2; **Fig. 1A, Fig. S1**).

**Figure 1.**
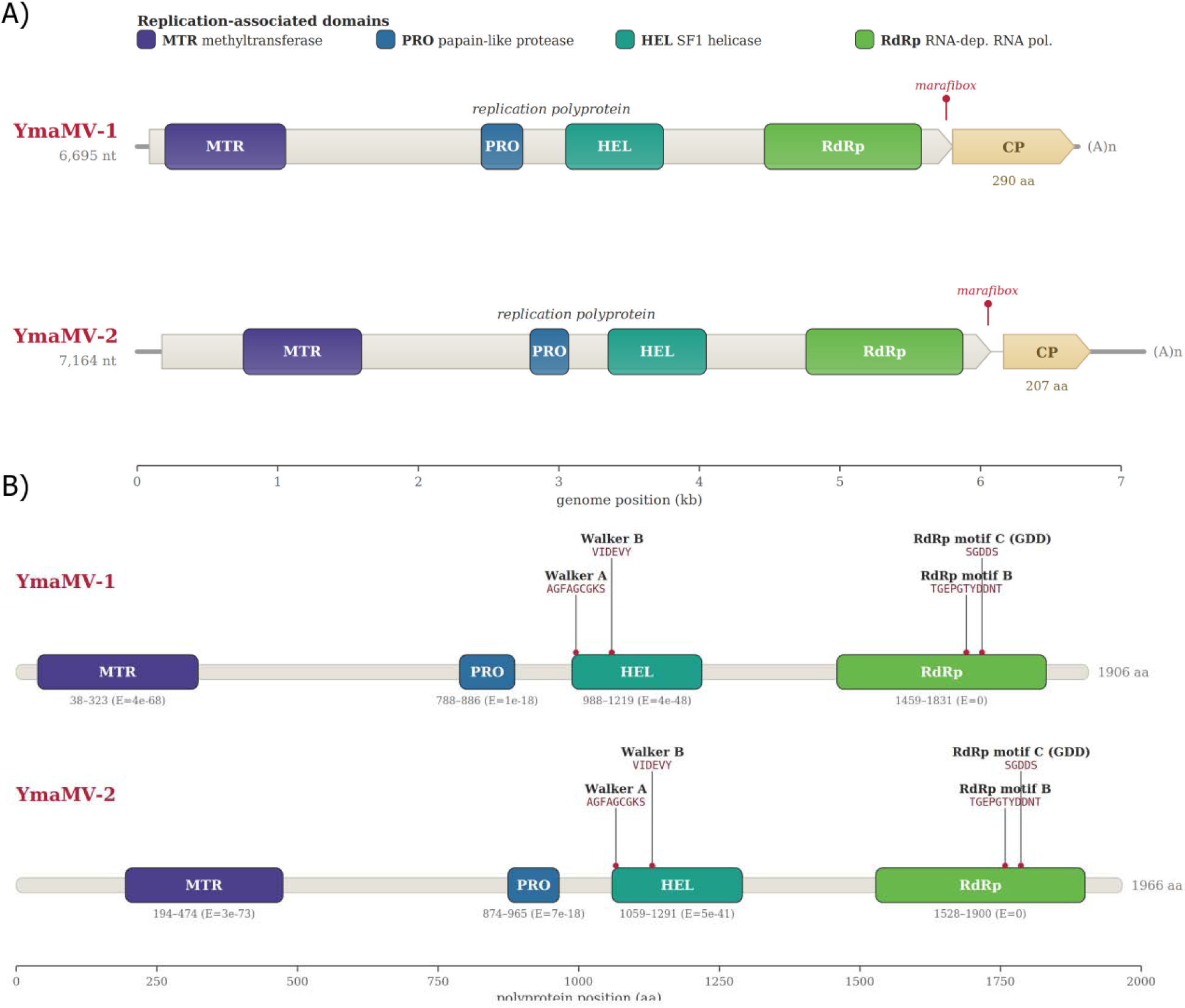
Genome organization and polyprotein architecture of the yerba mate marafiviruses. (**A**) Scale drawings of the YmaMV-1 (6,695 nt) and YmaMV-2 (7,164 nt) genomes, showing the replication-polyprotein ORF with its methyltransferase, protease, helicase and RdRp domains, the 3′ coat-protein cistron, the marafibox, and the untranslated regions. (**B**) Amino-acid-scale domain architecture with conserved domains (CD-Search) and catalytic motifs.

**Table 1.** Genome features of the three yerba mate viruses. Genome length, open reading frame and mature-peptide or coat-protein coordinates, untranslated-region boundaries, base composition, and the best-supported detection statistics (reads, assembled contigs, closest named reference and percent identity) for YmaMV-1, YmaMV-2 and YmaWV. Detection statistics for Cytorhabdovirus yerbamate, the internal positive control, are given in Table S15.

| **Virus** | **YmaMV-1** | **YmaMV-2** | **YmaWV** |
|---|---|---|---|
| Tentative name | yerba mate-associated marafivirus 1 | yerba mate-associated marafivirus 2 | yerba mate-associated waikavirus |
| Family; genus | Tymoviridae; Marafivirus | Tymoviridae; Marafivirus | Secoviridae; Waikavirus |
| Genome (nt) | 6,695 | 7,164 | 11,215 |
| GC content (%) | 53.2 | 51.7 | 40.3 |
| Genome organization | monopartite (+)ssRNA | monopartite (+)ssRNA | monopartite (+)ssRNA |
| Replication ORF (nt) | 88–5,805 | 176–6,073 | 168–10,718 |
| Polyprotein (aa) | 1,906 | 1,966 | 3,516 |
| Polyprotein domains | MTR–PRO–HEL–RdRp | MTR–PRO–HEL–RdRp | Ldr–CP1–CP2–CP3–HEL–VPg–PRO–RdRp |
| Coat protein(s) | CP1 290 aa / CP2 225 aa | CP1 291 aa / CP2 207 aa | CP1, CP2, CP3 (jelly-roll) |
| Marafibox (nt) | 5,756 | 6,054 | — |
| 5' UTR (nt) | 87 | 175 | 167 |
| 3' UTR (nt) | 22 | 377 | 497 (no poly-A) |
| Closest relative | Alfalfa virus F | Alfalfa virus F | Camellia virus A |
| Polyprotein identity to closest (%) | 52.6 (Alfalfa virus F) | 56.1 (Alfalfa virus F) | 38.4 (Camellia virus A) |

The CP of the two viruses initially appeared to differ in architecture. Their annotated products differ markedly in length (290 aa in YmaMV-1, 207 aa in YmaMV-2), and across the marafivirus reference panel annotated CPs separate into a compact class of ∼195–220 aa and an extended class of ∼268–295 aa bearing an N-terminal arm (**Fig. 2**). Structural modelling shows that both classes adopt the same single β-jelly-roll core, the longer form carrying an additional, largely extended N-terminal segment: the YmaMV-2 CP superposes on that of citrus sudden death-associated virus at 2.21 Å over 160 residues, and the two yerba mate CPs superpose on one another at 3.77 Å over 184 residues, the deviation dominated by the arm (Fig. 3). Examination of the cistrons resolves the apparent dichotomy: in both genomes, in-frame AUG codons upstream of the CP stop specify carboxy-co-terminal products of two size classes. In YmaMV-1, an AUG at nt 5801 (45 nt downstream of the marafibox) specifies the annotated 290-aa product and an internal AUG at nt 5996 a 225-aa product; in YmaMV-2, an AUG at nt 5912 specifies a 291-aa product and the AUG at nt 6164 (110 nt downstream of the marafibox) the annotated 207-aa product. Both viruses therefore encode a long (∼290-aa) and a short (∼207–225-aa) coat protein corresponding to CP1 and CP2, and the apparent length dichotomy among database entries reflects which start codon was annotated in each record rather than a difference in capsid architecture.

**Figure 2.**
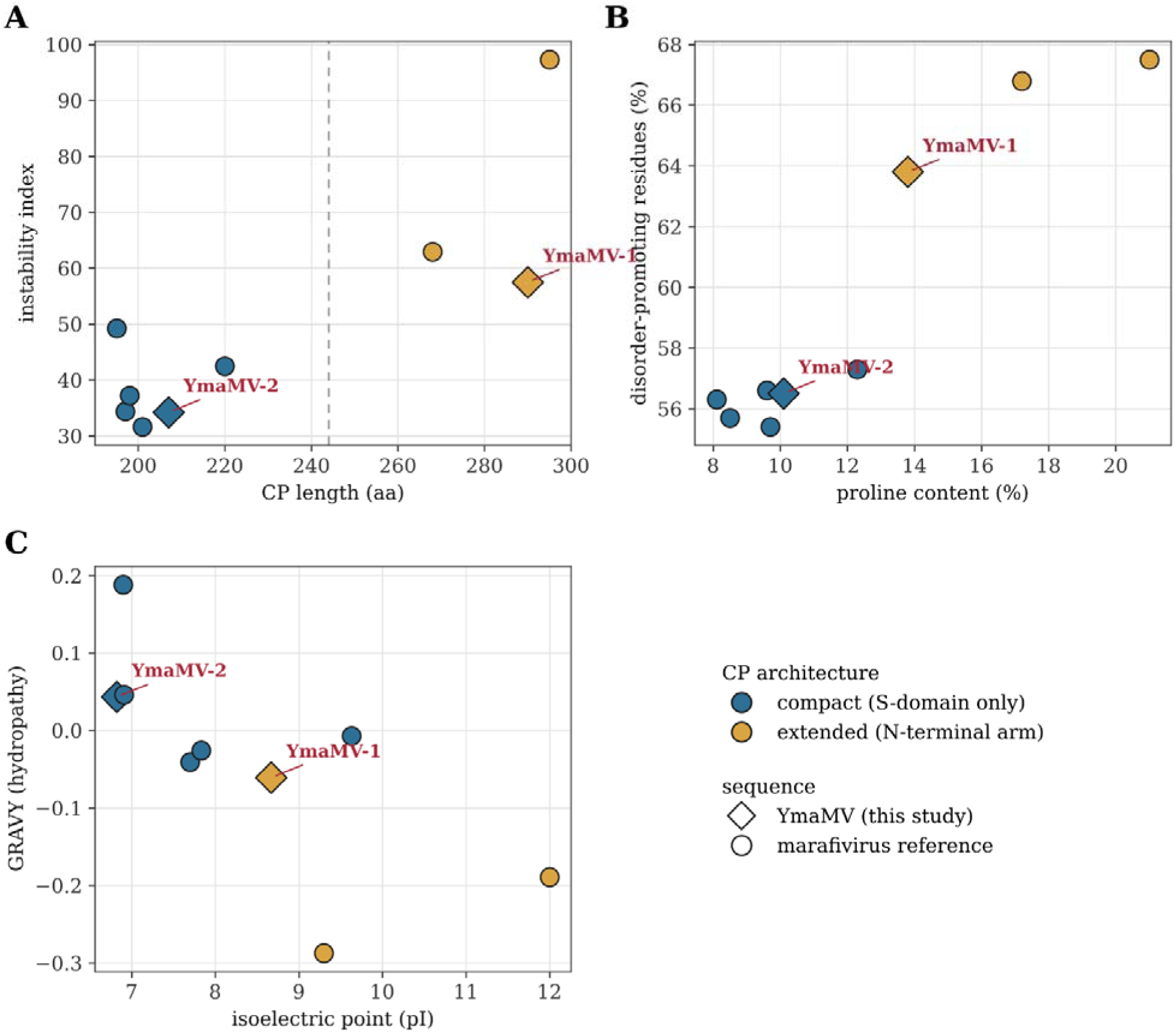
Coat-protein physicochemical properties of the marafiviruses. Instability index versus length (A), proline content versus disorder-promoting-residue content (B) and isoelectric point versus grand average of hydropathy (C), all computed with Biopython ProtParam (instability index of Guruprasad et al.; GRAVY on the Kyte–Doolittle scale; disorder-promoting residues taken as A, D, E, K, P, Q, R, S and T), for the nine annotated marafivirus coat proteins listed in Table S18. Points are coloured by architecture, distinguishing compact (∼195–220-aa) from extended (∼268–295-aa) forms, and the dashed line in (A) marks the gap between the two length classes; diamonds denote the two viruses described here, circles the reference panel. YmaMV-1 and YmaMV-2 (labelled) fall on opposite sides of that gap, an apparent dichotomy resolved in the text as the CP1/CP2 pair encoded by both viruses.

**Figure 3.**
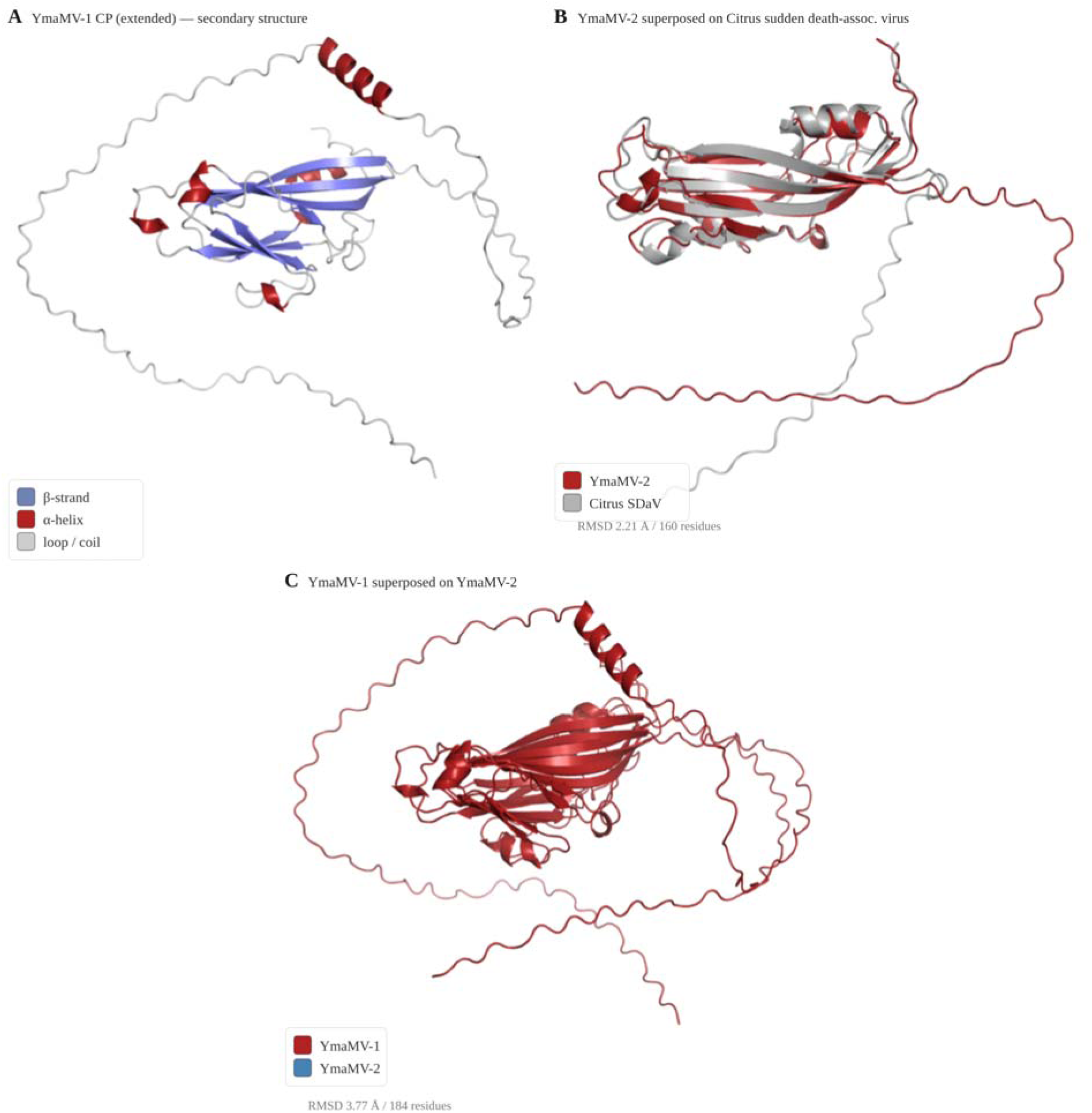
Predicted coat-protein structures of the marafiviruses. (A) ESMFold model of the YmaMV-1 coat protein, the extended length class, coloured by secondary structure (β-strand, α-helix, loop). (B) The YmaMV-2 coat protein superposed on that of citrus sudden death-associated virus (RMSD 2.21 Å over 160 residues). (C) The YmaMV-1 and YmaMV-2 coat proteins superposed on one another (3.77 Å over 184 residues). Both length classes adopt the same single β-jelly-roll core, the extended form carrying an additional, N-terminal arm that accounts for most of the deviation in (C). The arm is modelled at the same confidence as the jelly-roll core (mean pLDDT 0.77 for residues 1–83 against 0.77 for residues 84–290), so it is not an artefact of low model confidence. Models are predictions, not experimental structures.

YmaWV has a monopartite genome of 11,215 nt with a single ORF (nt 168–10,718) encoding a 3,516-aa polyprotein, flanked by an assembled 167-nt 5′ UTR and a 497-nt 3′ UTR, with no poly(A) tract recovered (GC 40.3%; **Fig. 4A**; **Table 1**). Domain search resolves five features with confidence, a Waikav_capsid_1 domain, an rhv-like jelly-roll capsid domain, an SF3 helicase, a Peptidase_C3G 3C-like protease and a Picornavirales RdRp, each with its catalytic signature (**Table S3**), but not the third coat protein, the VPg or the N-terminal leader, features standard in curated waikavirus annotations.

**Figure 4.**
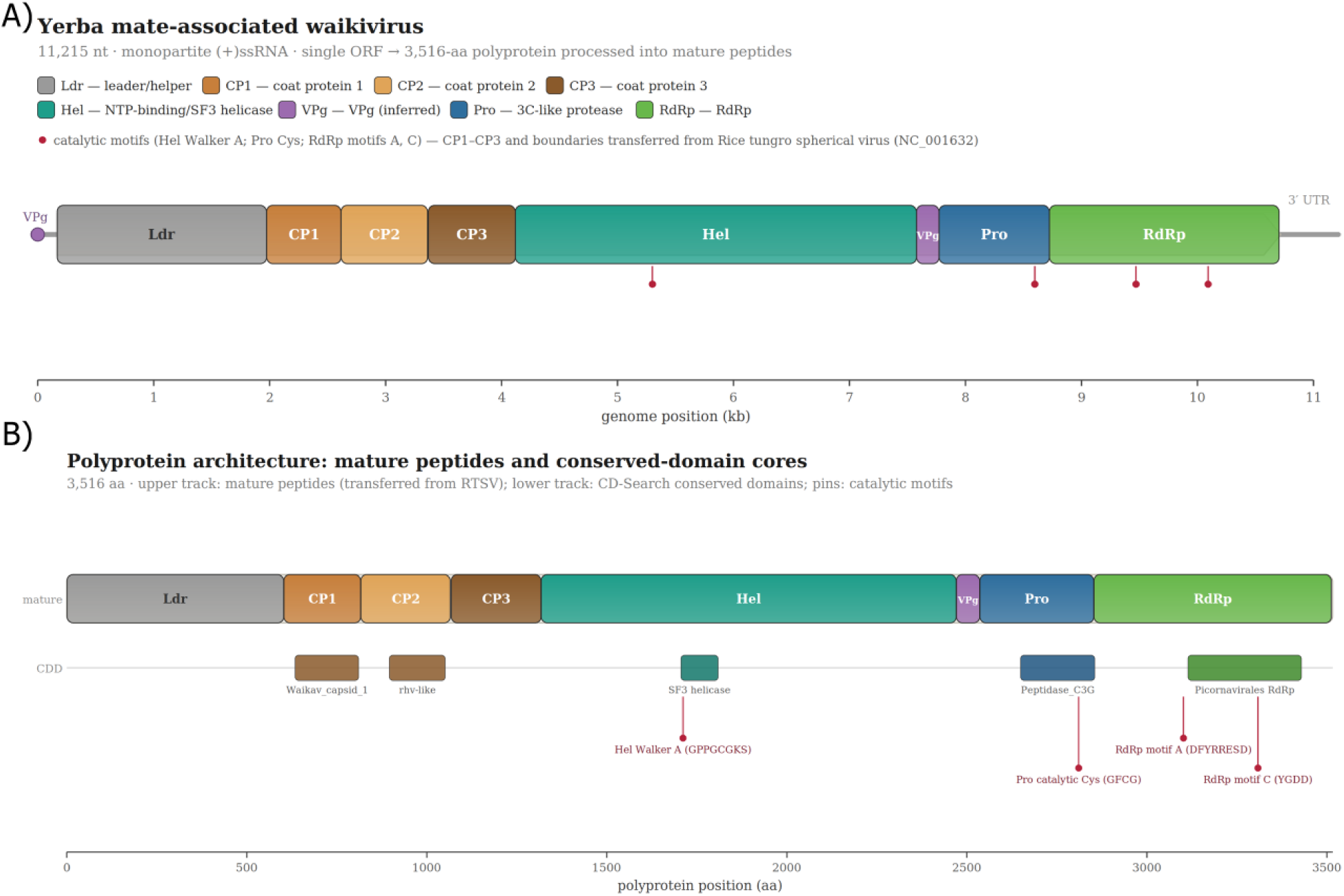
Genome organization and polyprotein processing of the yerba mate waikavirus. (**A**) Scale drawing of the 11,215-nt YmaWV genome, annotated as a mature-peptide map (leader, CP1, CP2, CP3, helicase, VPg, protease, RdRp) transferred from rice tungro spherical virus. (**B**) Two-track comparison of the transferred mature-peptide map (upper) with the independently detectable CD-Search domains (lower); the detectable domains fall precisely within the corresponding mature peptides.

Transferring the curated mature-peptide map of RTSV through the polyprotein alignment recovers the full complement (**Fig. 4A,B**; **Table S4**): a leader (aa 1–602), three CP (CP1, aa 603–816; CP2, aa 817–1065; CP3, aa 1068–1317), the helicase (aa 1318–2470), the VPg (aa 2471–2535), the protease (aa 2536–2852) and the RdRp (aa 2853–3512). The five independently detectable domains fall precisely within the corresponding transferred peptides (**Fig. 4B**), validating the transfer. The third coat protein, the feature most often missed by sequence search, is confirmed structurally (**Table S5**): independently folded models of CP1, CP2 and CP3 are all β-rich (27–33% strand) and each superposes on the RTSV capsid jelly-roll (CP2, 1.94 Å over 152 residues; CP1, 3.58 Å; CP3, 3.54 Å), and a structural search of the CP3 model against the Protein Data Bank returns exclusively *Picornavirales* capsid proteins among its top hits (E = 3.3 × 10 ¹ to 9.6 × 10 ). YmaWV therefore possesses the three-coat-protein architecture characteristic of the genus. Mean pLDDT across the predicted models ranges from 0.72 (YmaWV capsid domain) to 0.82 (YmaMV-2), placing all of them in the confident band, with the YmaWV model the weakest (32.7% of residues below 0.70; Table S19). No additional ORF of 40 codons or more occurs downstream of ORF1 in the assembled 497-nt 3′ region, so the small 3′-proximal ORFs described in other waikaviruses are not recovered here; a 72-codon ORF in the +1 frame overlaps the 3′ end of ORF1, but within a cistron of this length such an ORF is not distinguishable from chance. Since these features would lie in the region of the assembly most vulnerable to truncation, their absence is a property of the sequence recovered rather than evidence that the virus lacks them.

None of the three viruses shows evidence of recombination (**Fig. S2, S3**; **Tables S6, S7**). In sliding-window scans across the polyprotein the best-matching reference is consistent along each genome, alfalfa virus F in 47% and 36% of windows for the two marafiviruses, and for YmaWV the three members of its own clade win 92% of windows (camellia virus A, 41%; actinidia yellowing virus 1, 28%; persimmon waikavirus Waika4, 23%), with no spatially coherent, block-wise switch to a phylogenetically distant donor. The divergence of all three viruses is therefore not attributable to chimerism between known lineages.

### Phylogenetic placement, novelty and absence of recombination

The two marafiviruses fall within the genus *Marafivirus* in the maximum-likelihood polyprotein phylogeny, on long terminal branches, each most closely related to alfalfa virus F (**Fig. 5A**). They do not form a clade to the exclusion of other marafiviruses and are more divergent from one another than YmaMV-2 is from several established species; coat-protein identities to all classified relatives lie far below the 90% capsid-protein criterion of the family, and polyprotein identities are correspondingly low; whole-genome nucleotide identity, the quantity to which the 80% criterion formally applies, is given alongside them in Table 2. Both viruses therefore fall below the *Marafivirus* species-demarcation thresholds (**Fig. 6A**; **Table 2**). YmaMV-1 and YmaMV-2 are thus two distinct new species, and their independent placement indicates separate origins rather than in-situ diversification of a single lineage within yerba mate.

**Figure 5.**
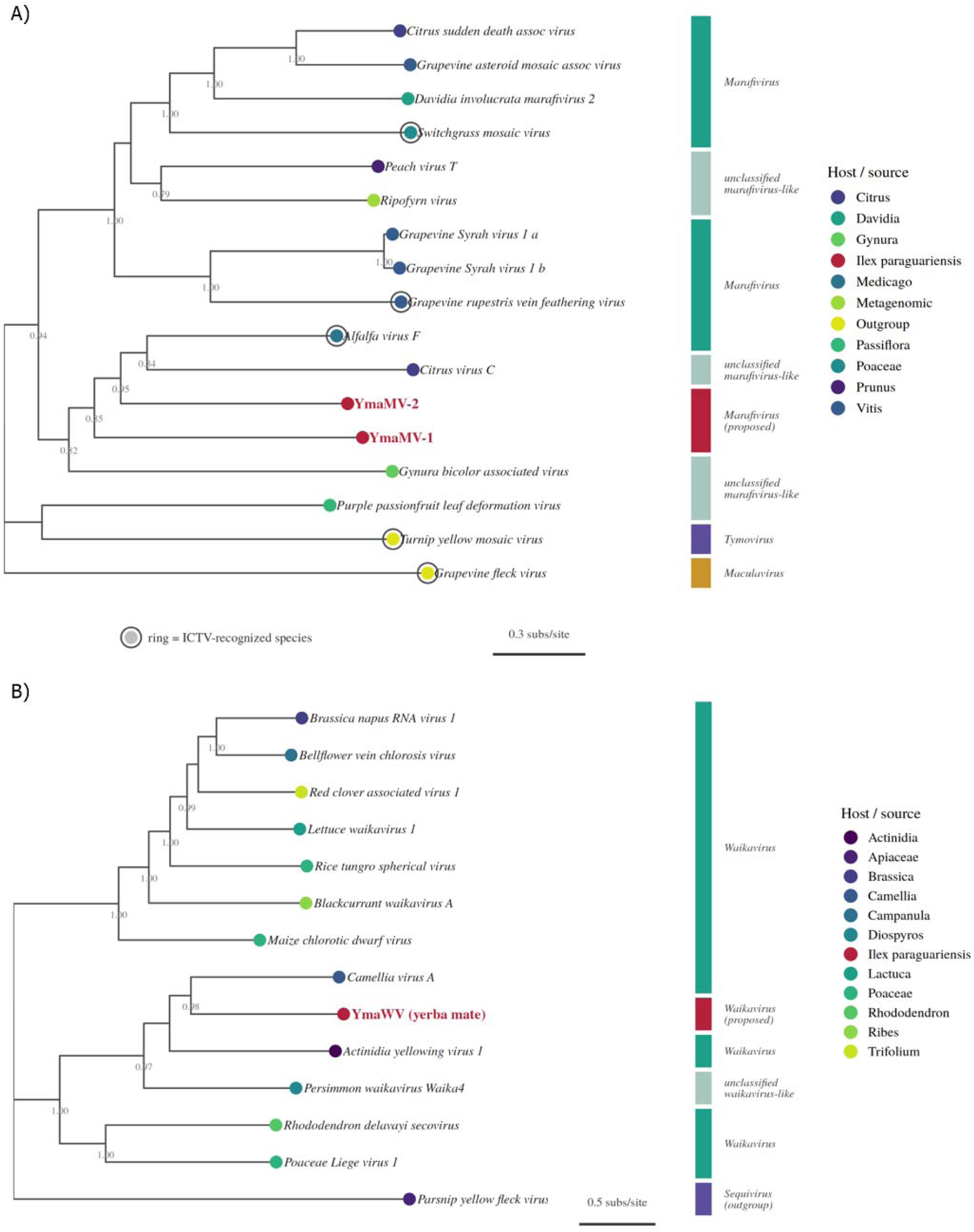
Phylogenetic placement and divergence of the three viruses. (**A**) Maximum-likelihood polyprotein phylogeny of marafiviruses and tymovirids (LG+Γ, SH-like support), rooted on turnip yellow mosaic virus; YmaMV-1 and YmaMV-2 (bold) fall within *Marafivirus* on long branches. (**B**) Maximum-likelihood polyprotein phylogeny of waikaviruses, rooted on parsnip yellow fleck virus; YmaWV (bold) is sister to camellia virus A within a clade of woody-perennial-host viruses. Scale bars, substitutions per site.

**Figure 6.**
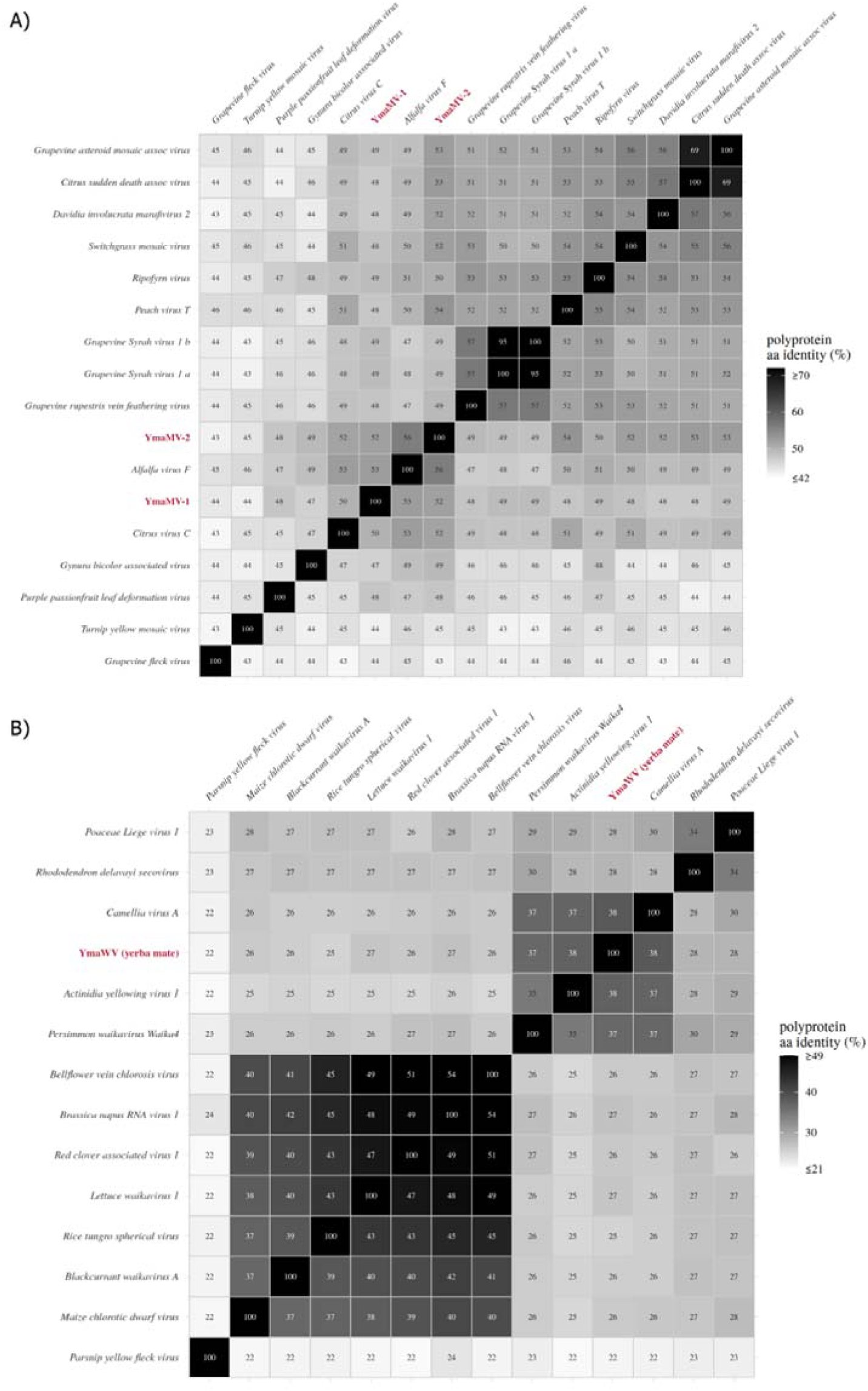
Pairwise amino-acid identity matrices for the marafivirus (A) and waikavirus (B) polyprotein sets. Each cell gives percentage amino-acid identity over the full polyprotein alignment, shaded on the greyscale bar beside each panel and clipped at the values indicated; the yerba mate viruses are highlighted in red, and the respective outgroups are included in each matrix.

**Table 2.** Species demarcation. Pairwise amino-acid identity of each virus to its closest classified relatives, for the complete polyprotein and coat protein in the marafiviruses and for the complete polyprotein, the protease–polymerase region and the coat-protein module in the waikavirus, against the relevant Tymoviridae and Secoviridae species-demarcation criteria. All values fall below the thresholds separating species in the respective families. Marafivirus coat-protein identities were derived by local alignment to the Alfalfa virus F polyprotein, which carries no separate coat-protein annotation.

YmaWV nests within the waikavirus radiation as the sister lineage of camellia virus A, in a strongly supported clade further comprising actinidia yellowing virus 1 and persimmon waikavirus Waika4, a clade of viruses of woody perennial hosts (**Fig. 5B**). It is markedly divergent from all classified relatives: whole-polyprotein identity to camellia virus A is 38.4%, with all other waikaviruses between 25% and 38% and the Sequivirus outgroup at 22% (**Fig. 6B**; **Table 2**). In the regions used for Secoviridae species demarcation, YmaWV shares 46.6% identity in the protease–polymerase region with camellia virus A and approximately 50% in the coat-protein module, far below the thresholds separating secovirid species and comparable to the values (41% protease–polymerase, 26% coat protein) that led Poaceae Liège virus 1 to be recognized as a distinct, unclassified secovirid [**12**]. YmaWV is accordingly a new species, at a depth of divergence compatible either with inclusion in the genus Waikavirus or with provisional classification as an unclassified waikavirus-like secovirid.

### Selective constraint, capsid architecture and untranslated-region structure

Because synonymous divergence from the closest relatives is saturated in every domain (dS > 1 or non-estimable; **Table S8**), pairwise dN/dS is uninformative, and selective constraint was instead quantified from per-site conservation profiles (**Fig. 7, 8; Tables S8, S9**). In all three viruses the RdRp is the most conserved domain, and hence under the strongest purifying selection (mean conservation 0.799 in YmaMV-1; 0.605 in YmaWV), followed in the marafiviruses by the helicase (0.710) and methyltransferase (0.692) and in the waikavirus by the coat proteins (0.466–0.519); constraint is weakest on the marafivirus protease and on the waikavirus leader (0.367) and VPg (0.335). Projected onto the coat-protein structures, this constraint resolves spatially as a conserved β-jelly-roll core surrounded by variable, surface-exposed loops in both viruses (Fig. 7, 8). Codon usage is likewise shaped by selection: YmaWV has a low third-position GC content (34.2%) and stronger codon bias than its host (effective number of codons 44.6 versus 54.4), lies below the neutral Wright expectation, and jointly suppresses the CpG (0.40) and UpA (0.49) dinucleotides below host values, with the regression of GC12 on GC3 across the viral set giving a GC12–GC3 slope of 0.16 (R² = 0.33), indicating that variation at third positions is largely decoupled from that at first and second positions (**Fig. S4, S5; Tables S10, S11**); the marafiviruses show comparable departures.

**Figure 7.**
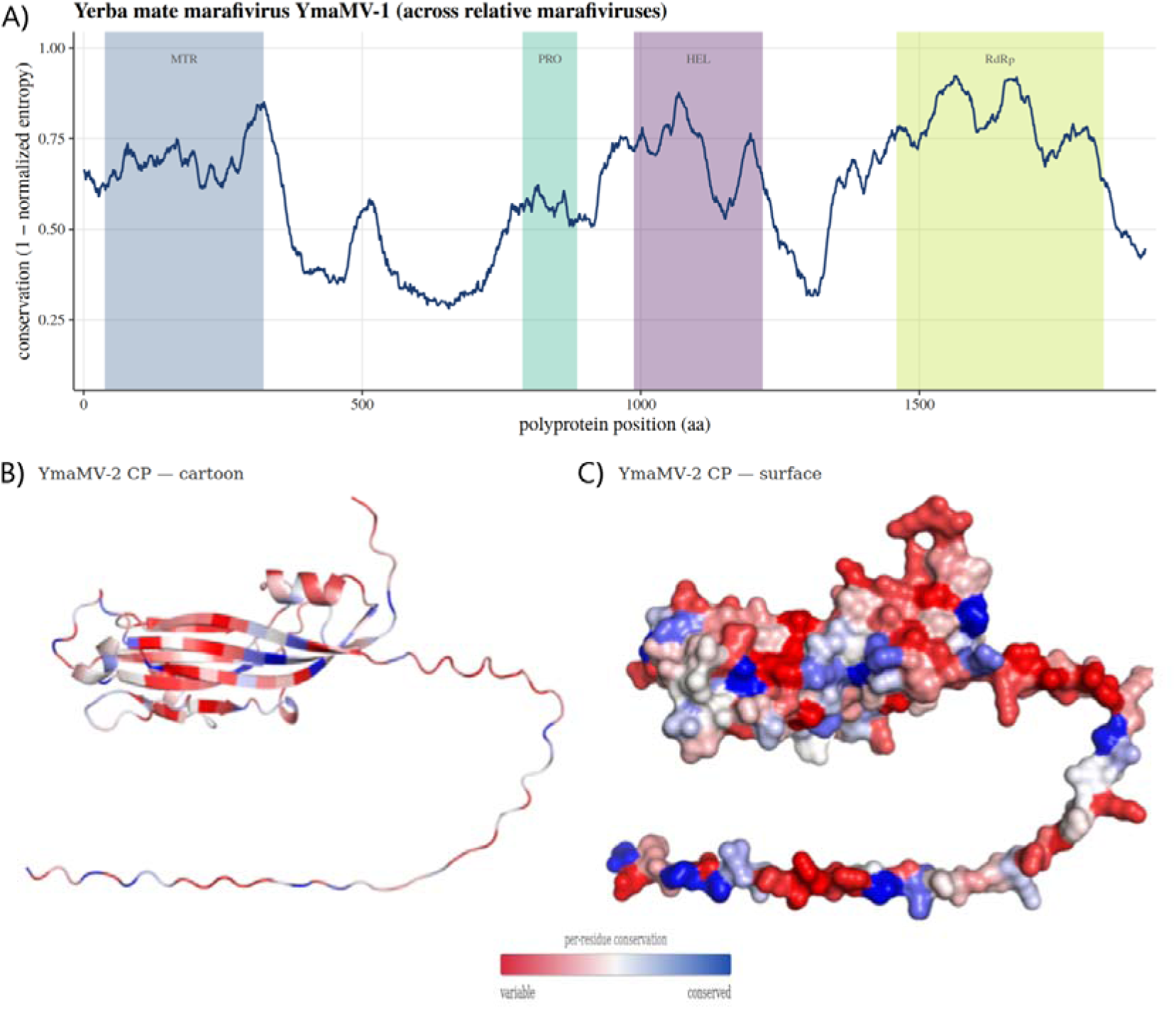
Selective constraint in the marafiviruses. (A) Per-site conservation (1 − normalized entropy) along the YmaMV-1 polyprotein across the genus, with domains shaded. Conservation mapped onto the YmaMV-2 coat-protein structure as cartoon (B) and surface (C) (variable, red; conserved, blue); the colour scale applies to this figure.

**Figure 8.**
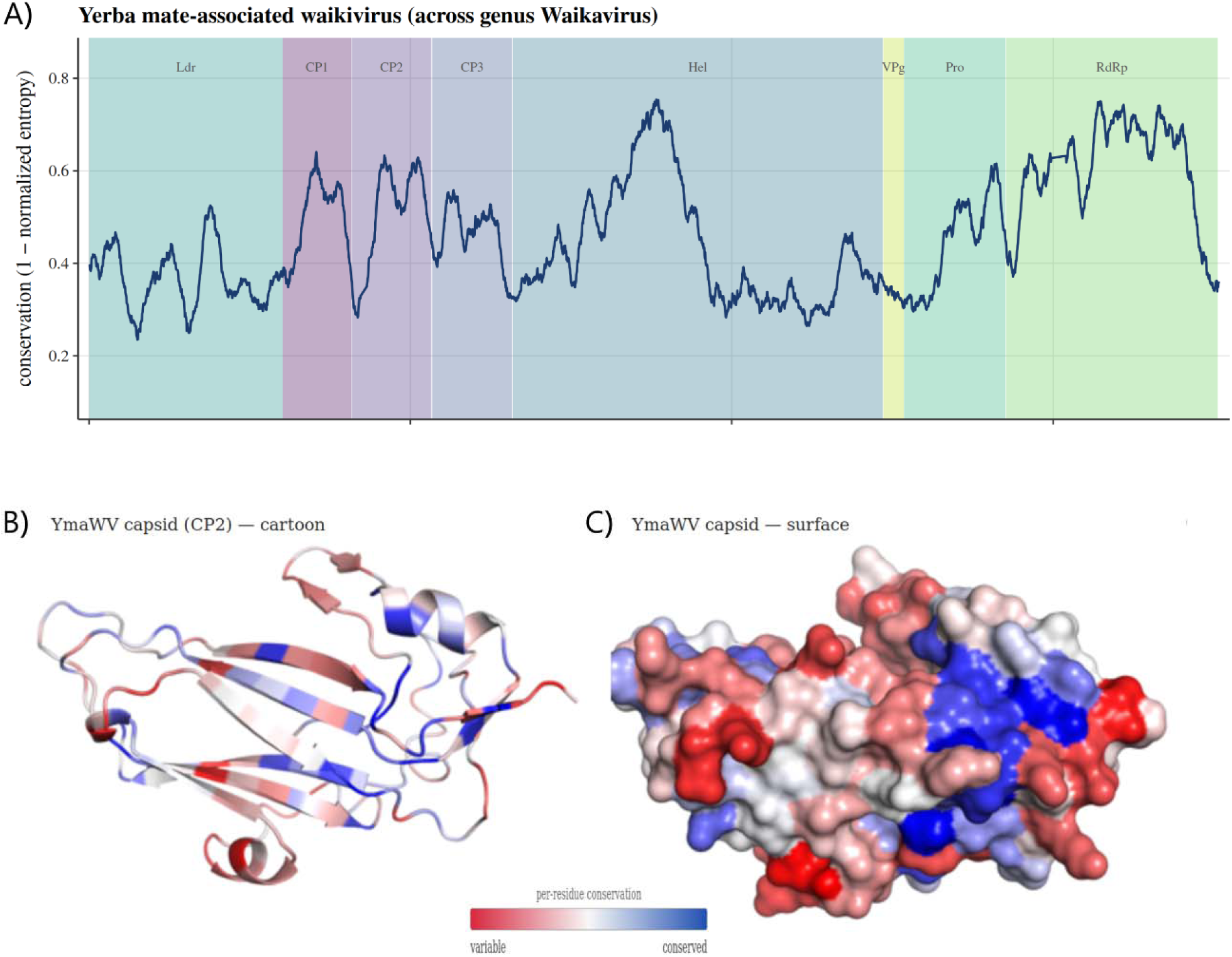
Selective constraint in the waikavirus. (A) Per-site conservation (1 − normalized entropy) along the YmaWV polyprotein across the genus, with domains shaded; the RdRp is the most conserved domain. Conservation mapped onto the YmaWV coat-protein structure as cartoon (B) and surface (C) (variable, red; conserved, blue); the colour scale applies to this figure.

The CP of all three viruses adopt canonical capsid folds compatible with assembled particles. The YmaWV capsid domain superposes on the type species RTSV at 1.99 Å and on camellia virus A at 1.75 Å despite ∼50% identity (**Fig. 9A**). Template-based icosahedral modelling yields particles of the expected symmetry and size: the YmaMV-2 coat protein superposed onto the turnip yellow mosaic virus capsid and expanded by icosahedral symmetry gives a 180-subunit T=3 particle of ≈32 nm (**Fig. 9B**), and the three YmaWV CP superposed onto the cowpea mosaic virus protomer give a 180-subunit pseudo-T=3 particle of ≈32 nm (**Fig. 9C**), the architecture expected of a secovirid built from three distinct CP; the assignment of coat proteins to positions within the waikavirus protomer is provisional.

**Figure 9.**
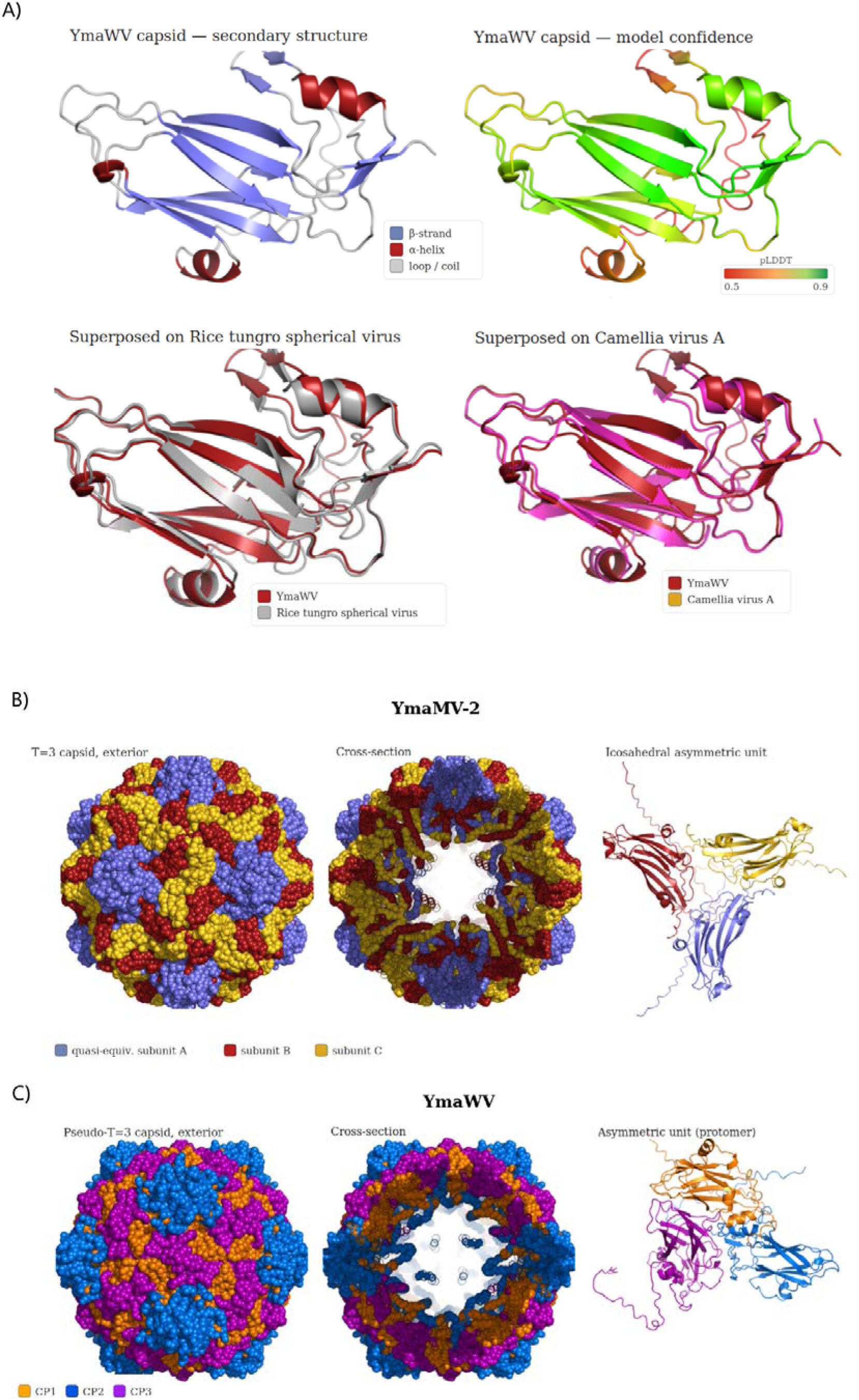
Capsid structure and pseudo-atomic particle models. (A) ESMFold model of the YmaWV capsid jelly-roll (secondary structure and model confidence) and its superposition on rice tungro spherical virus (1.99 Å) and camellia virus A (1.75 Å). (B) Pseudo-atomic T=3 capsid model of YmaMV-2 (≈32 nm) built on the turnip yellow mosaic virus template: exterior, cross-section and asymmetric unit. (C) Pseudo-atomic pseudo-T=3 capsid model of YmaWV (≈32 nm) built on the cowpea mosaic virus template, coloured by CP1/CP2/CP3; coat-protein-to-position assignment is provisional.

A structural distinction separates YmaWV from the grass-infecting waikaviruses. In RTSV, an extensive, highly structured 5′ UTR functions as an internal ribosome entry site; the YmaWV 5′ UTR is short (167 nt) and only weakly structured (−0.16 kcal/mol/nt; z = +0.9 against composition-matched shuffles), against −0.31 kcal/mol/nt for the 514-nt RTSV 5′ UTR, and the assembled 5′ terminus is therefore too short and insufficiently folded to accommodate an IRES of that type. Because termini recovered from high-throughput sequencing data are tentative, this comparison bounds the element present in the assembly rather than excluding one from the genome (**Fig. S6**). The YmaWV 3′ UTR, by contrast, is extensively base-paired (−0.32 kcal/mol/nt).

### Host attribution, virome composition and distribution in the field

Because the viruses were discovered by metagenomics rather than from a purified isolate, their attribution to yerba mate rests on the composition of the source library, which is decisively host-dominated (**Fig. 10A**). Reads assigned to the genus *Ilex* sum to 515,154 reads per million (rPM) across 40 nominal species at a median nucleotide identity of 97%. A well-sequenced European congener, *Ilex aquifolium*, absorbs the largest share (498,567 rPM at 96.2% identity) and the intended host *I. paraguariensis* is recovered at 10,335 rPM but at the highest identity of the group (97.2%), the expected consequence of an under-sequenced host, whose reads distribute onto the best-assembled congener while retaining high identity. Non-*Ilex* plants sum to a superficially large 356,509 rPM, but their identity structure refutes a contamination interpretation: 343,469 of those rPM fall in the 83–86% identity band, and only 66 rPM across 18 species exceed 94% identity, the threshold at which a genuinely co-extracted plant would necessarily appear. The read-weighted plant-identity distribution is accordingly bimodal, an *Ilex* peak at 96–97% and a separate non-*Ilex* peak at 84–85% (**Fig. 10B**), the signature of conserved host reads cross-matching distant references rather than of a second plant host. The largest non-Ilex signal, Camellia sinensis at 133,008 rPM, aligns at only 85% identity, far below the ∼99% expected of fresh tissue, and exemplifies the artefact; genuine low-level contamination cannot be formally excluded but is quantitatively negligible and cannot account for the well-supported viruses.

**Figure 10.**
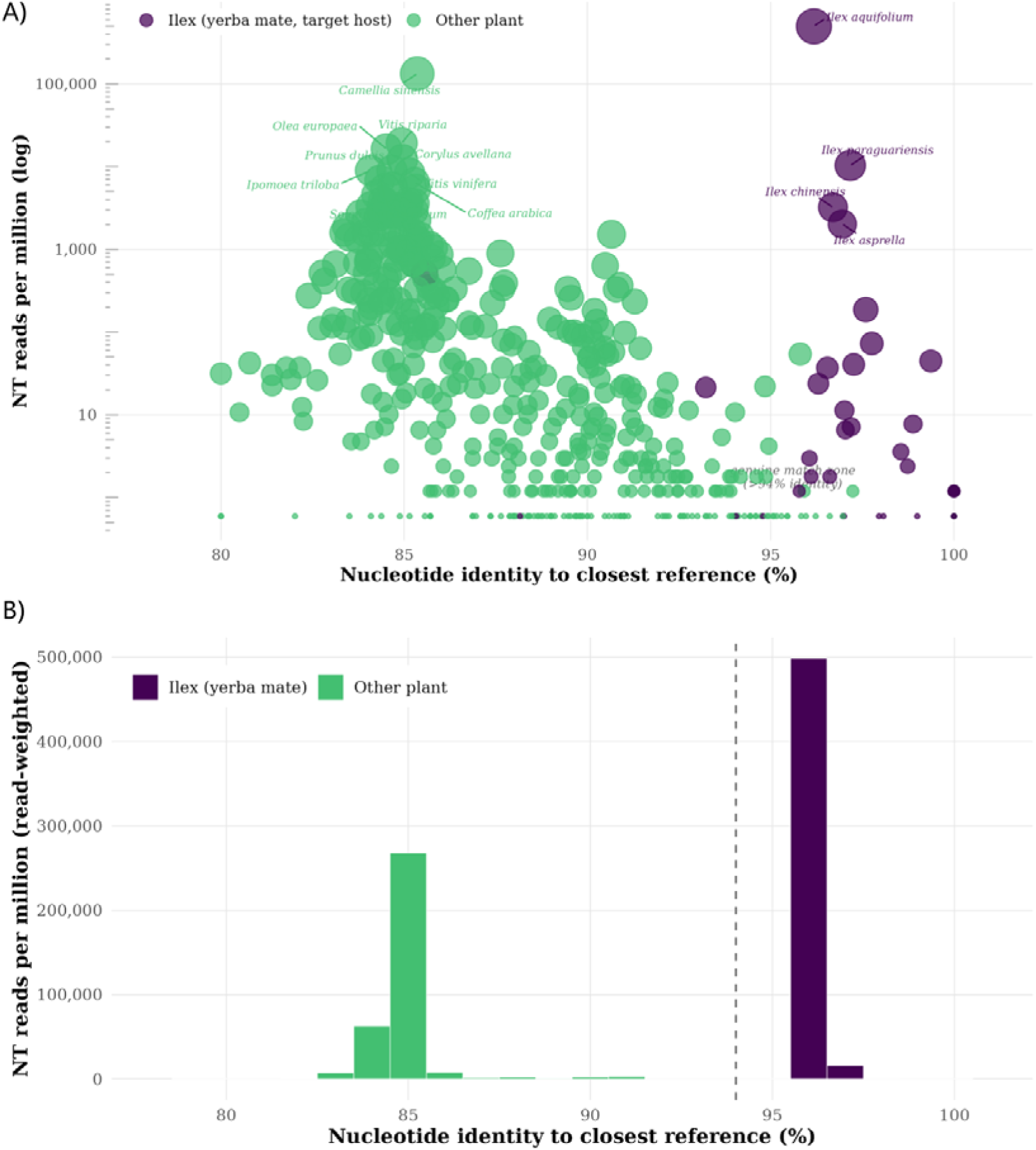
Host attribution in the yerba mate root metagenome. (**A**) Every plant taxon positioned by nucleotide identity to its closest reference (x) and NT reads per million (y, log), coloured by *Ilex* (yerba mate, target host) versus other plant and sized by read count; the shaded region marks the >94% genuine-match zone. *Ilex* taxa, led by *I. aquifolium* and the intended host *I. paraguariensis*, occupy the high-identity zone with the greatest read support, whereas ∼1,140 non-*Ilex* plants form a dense cloud at 84–85% identity. (**B**) Read-weighted distribution of nucleotide identity to the closest reference across all plant taxa, split by *Ilex* versus other plant; the dashed line marks the 94% threshold. The distribution is bimodal, with almost no non-*Ilex* plant reads above 94%.

The virome comprises 60 viral species and is overwhelmingly positive-sense single-stranded RNA (48 of 60 species), dominated by the order *Tymovirales* and a smaller *Secoviridae/Picornavirales* set (**Fig. 11, 12**). Its most abundant member is decisive for interpretation: Cytorhabdovirus yerbamate, the ICTV-ratified yerba mate cytorhabdovirus [**24**], is recovered at 1,213 rPM with 2,036 reads, 14 assembled contigs and 99.6% identity to its reference (**Fig. 11A**, **Table 1**). Its near-exact recovery confirms that genuine yerba mate viral sequences are present and well assembled, and provides an internal positive control at the high-identity, high-support corner where a true host virus must sit. Against this control, the three novel viruses are divergent but robustly supported: their closest references span 41–75% protein identity, yet their best-supported divergent hits combine low identity with long protein alignments (371 aa at 51%; 190 aa at 46%) rather than short, marginal matches (Fig. 11B, 13), placing them in the region where low identity reflects genuine evolutionary distance. Because *Tymoviridae* and *Secoviridae* infect only plants, and the sole plant present at genuine identity is yerba mate, the most parsimonious host of the two marafiviruses and the waikavirus is *I. paraguariensis*; the appearance of Camellia-associated marafi- and waikaviruses among the closest references indicates that related viruses occur in other hosts, and the phylogenetic placement developed above is required for definitive attribution.

**Figure 11.**
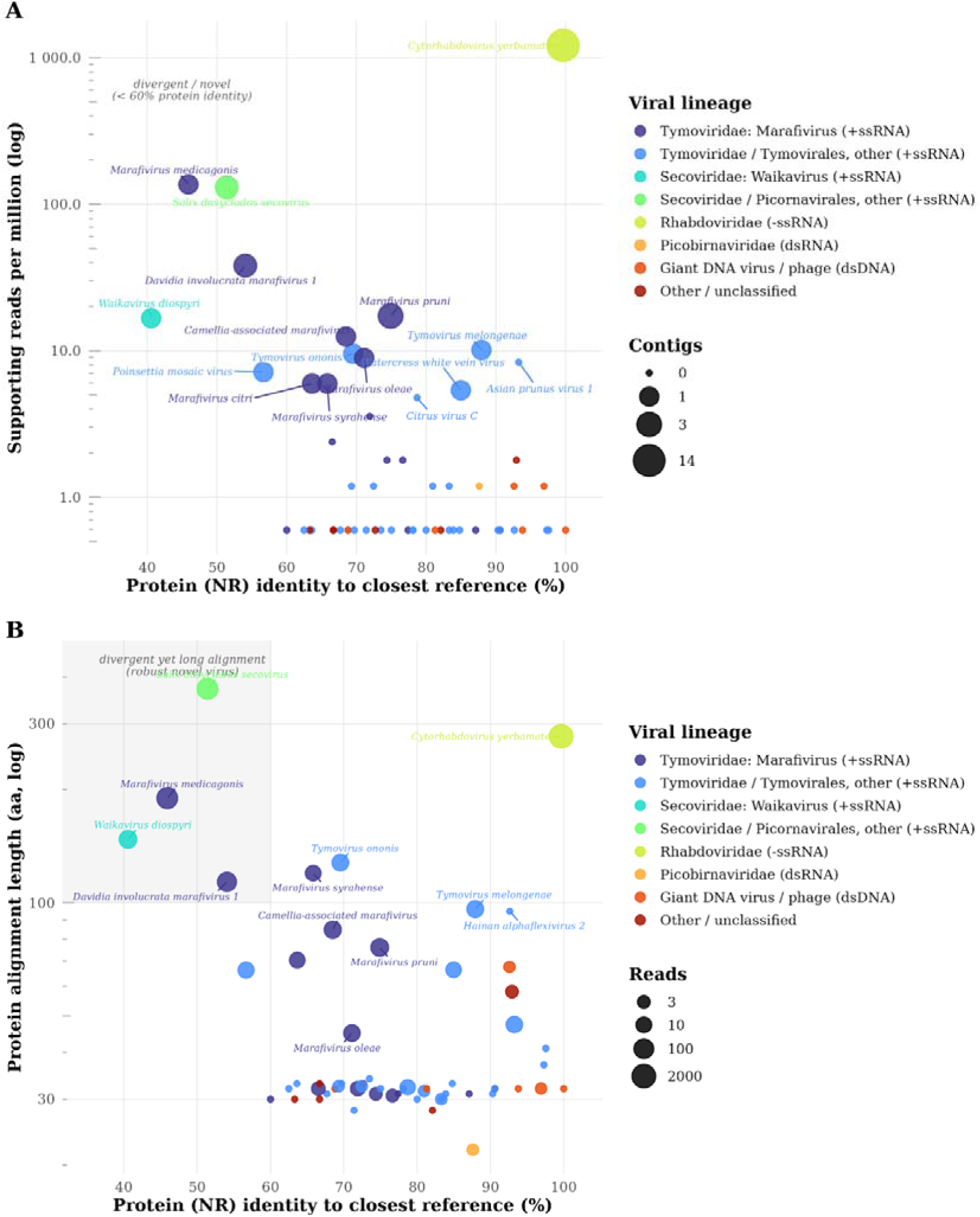
The yerba mate virome and the novelty of the three viruses. (A) Each viral taxon by protein identity to its closest reference (x) and supporting reads per million (y, log), sized by assembled-contig count and coloured by viral lineage; the shaded region (<60% identity) marks divergent/novel taxa, and the ICTV-ratified *Cytorhabdovirus yerbamate* anchors the high-identity corner as an internal positive control. (B) Protein alignment length versus identity, showing that the novel viruses combine low identity with long alignments.

**Figure 12.**
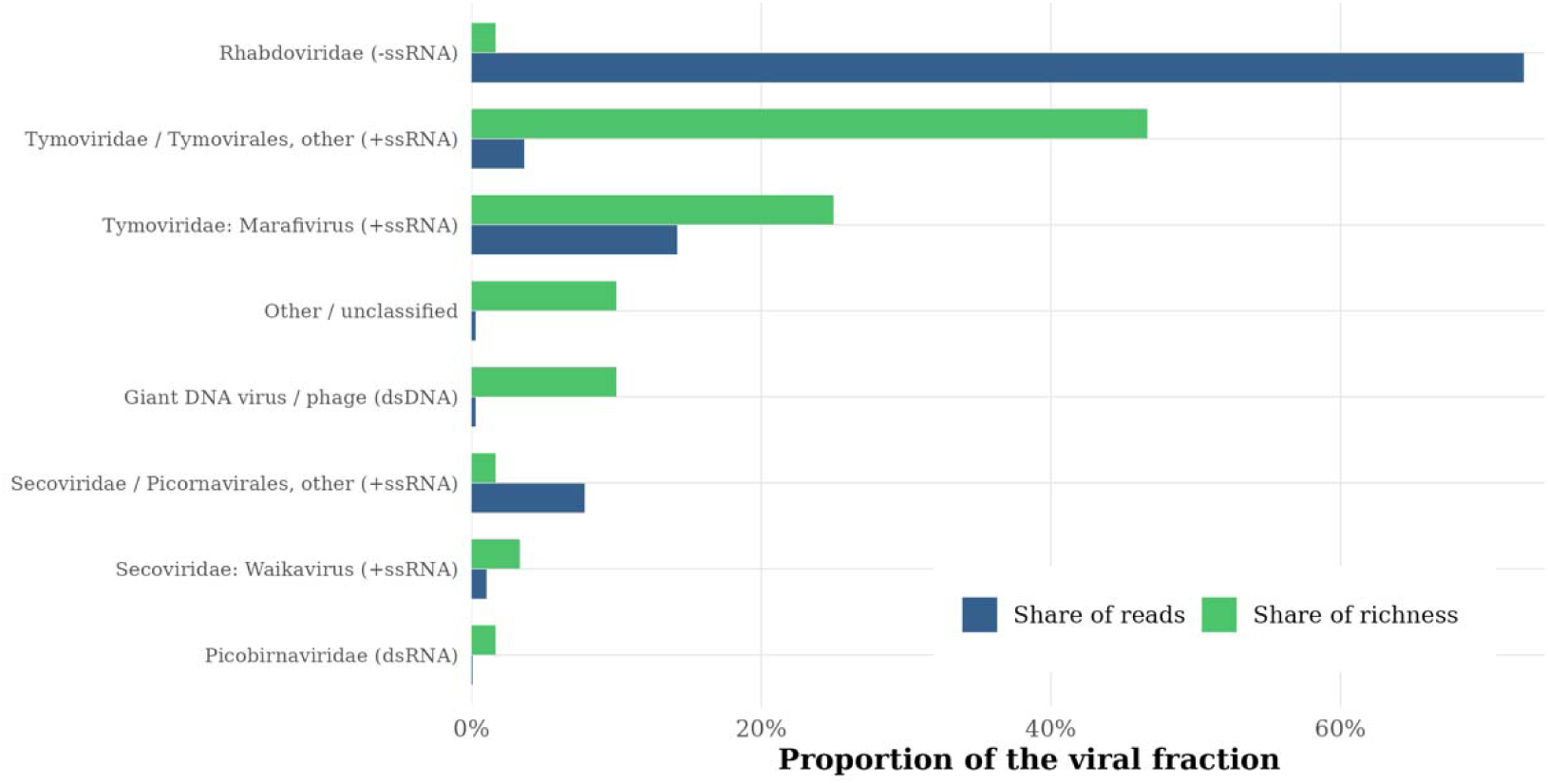
Share of viral richness and of viral reads by lineage. Each viral lineage recovered from the yerba mate root metagenome is given as its proportion of the total viral fraction, measured both by the number of distinct taxa (share of richness) and by supporting reads (share of reads). Rhabdoviridae dominate read abundance, reflecting the high-titre Cytorhabdovirus yerbamate infection of the library, whereas the Tymovirales and in particular the genus Marafivirus dominate taxon richness; Secoviridae and other Picornavirales, giant DNA viruses and phages, Picobirnaviridae and unclassified contigs account for the remainder. The two measures are discordant by design: richness counts taxa irrespective of titre, abundance weights them by it.

The non-plant eukaryotic and bacterial fractions of the library describe a coherent rhizosphere community (**Fig. S7**). The bacterial fraction is led by *Pseudomonadota* and followed by *Bacillota* and *Actinomycetota*, with the soil “long tail” of *Acidobacteriota, Verrucomicrobiota, Planctomycetota, Chloroflexota* and *Myxococcota* and nitrogen-fixing *Bradyrhizobium* among its genera; the fungal community (985 taxa) is dominated by the arbuscular-mycorrhizal symbiont *Rhizophagus irregularis* and structured into mycorrhizal, root-pathogen (*Fusarium, Ilyonectria*) and endophyte guilds (**Fig. S7B**). This guild structure is that expected of a yerba mate root system and indicates that the eukaryotic signal outside *Ilex* is dominated by genuine root associates rather than contaminant plants.

A k-mer search of assembled public sequence data establishes YmaWV as a widespread and persistent yerba mate virus (**Fig. 14 A,B; Table 3**). It is present in ten publicly archived sequencing runs from two independent BioProjects, exclusively in *I. paraguariensis*, representing eight distinct BioSamples: all six leaf libraries, and all six BioSamples, of a 2018 drought-stress experiment in Corrientes province (PRJNA375923), and four of the seven runs, representing two BioSamples, of a 2016 transcriptome project in Misiones province (PRJNA315513), sites ∼300 km apart within the yerba mate belt of north-eastern Argentina. Estimated average nucleotide identity to YmaWV ranges from 96.8% to 99.1% and genome k-mer coverage reaches 76%, indicating a single circulating lineage; the virus occurs in drought-stressed and control plants alike, consistent with persistent systemic infection independent of the treatment. The marafiviruses are detected in five runs, representing three BioSamples, all from the Misiones project, and only through the 3′ third of the YmaMV-1 genome (**Fig. 14C; Table S12**).

**Figure 13.**
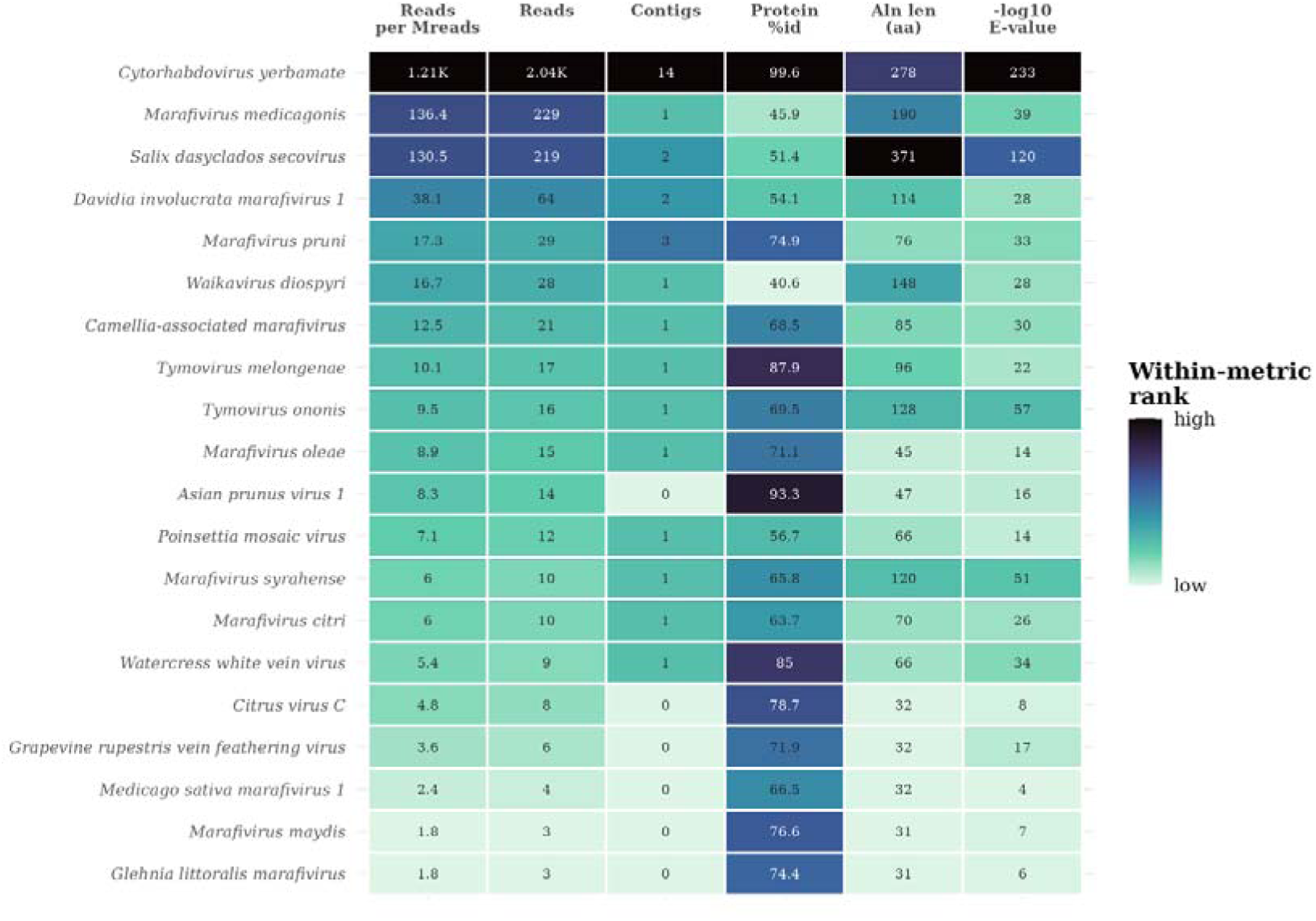
Confidence dashboard for the 20 best-supported viral taxa across six evidence metrics. Taxa are ordered by supporting reads per million. Each cell carries the value of the metric itself, reads per million, raw read count, assembled-contig count, protein identity to the closest reference (%), alignment length (aa) and −log10 E-value, while its shading encodes that value’s rank within its own column, so that metrics on different scales remain comparable across rows. The ICTV-ratified Cytorhabdovirus yerbamate ranks top on every metric except alignment length and serves as an internal positive control; the next-ranked taxa combine comparable read and alignment support with protein identities of 40–55%, the signature of the divergent viruses characterized here.

**Figure 14.**
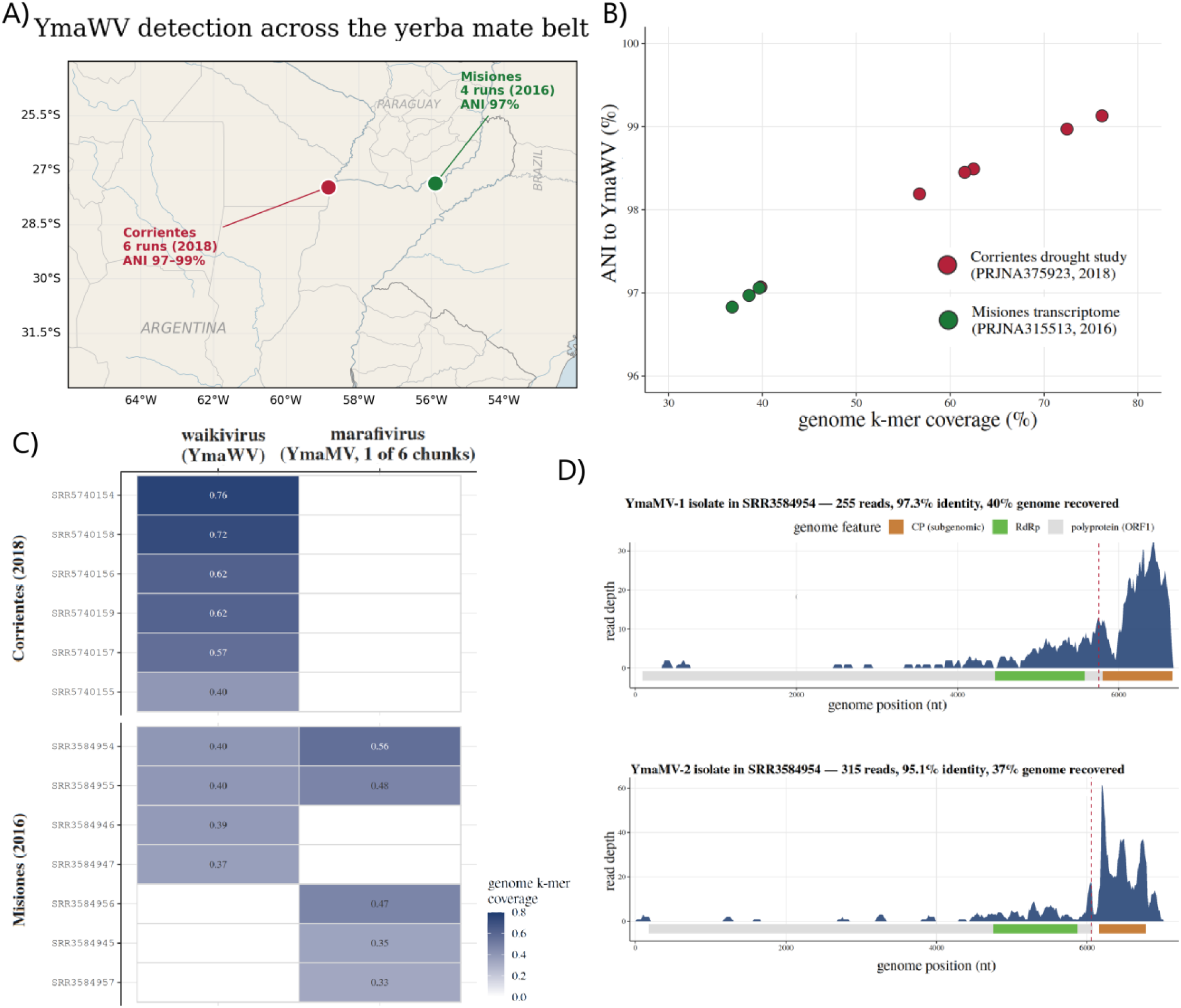
Distribution, mixed infection and subgenomic-driven detection. (A) Detection sites of YmaWV in the yerba mate belt of north-eastern Argentina. (B) Genome k-mer coverage versus average nucleotide identity for each positive SRA run, by study; YmaWV is recovered from ten runs of two BioProjects, exclusively in I. paraguariensis. (C) Co-occurrence matrix of the waikavirus and the marafivirus across yerba mate libraries. (D) Genome-wide read-depth profiles of the YmaMV-1 and YmaMV-2 isolates recovered from run SRR3584954, with the marafibox and coat-protein region marked; coverage is low across the genome and strongly enriched over the 3′ coat-protein subgenomic region.

**Table 3.** Distribution of YmaWV in public sequence data. The ten positive SRA runs, with BioProject and BioSample accession, sampling province and coordinates, tissue, release year, genome k-mer coverage and estimated average nucleotide identity. Complete run metadata are given in Table S16.

Runs SRR3584954 and SRR3584955 are positive for both a marafivirus and the waikavirus, and read-level interrogation of SRR3584954 resolves a mixed infection (**Fig. 14C,D**). Of 570 unique viral reads, 255 are assigned to YmaMV-1 and 315 to YmaMV-2, recovering ∼40% and ∼37% of the respective genomes at read identities of 97.3% and 95.1%; together with the waikavirus, this single plant carried a mixed infection by three novel viruses of two families. In both marafiviruses read depth is low but continuous across the 5′ and central genomic regions and rises steeply over the 3′ coat-protein region, beginning immediately downstream of the marafibox and peaking within the coat protein (36× for YmaMV-1, 64× for YmaMV-2; **Fig. 14D**). The coverage profile thus resolves the two viral RNA species of a replicating tymovirid, a low-abundance genomic RNA and an abundant coat-protein subgenomic RNA transcribed from the marafibox, and detection of the marafiviruses in assembled archive data was confined to the latter.

The marafivirus sequences recovered from this library are distinct field isolates rather than the reference genomes (**Fig. 15**; Table 4). Fixed consensus divergence comprises 18 coding substitutions in YmaMV-1 (3 non-synonymous, 15 synonymous; pN/pS = 0.20) and 29 in YmaMV-2 (0 non-synonymous, 29 synonymous; pN/pS = 0.00), with transition/transversion ratios of 3.5 and 5.0. Each virus is additionally present as a population of haplotypes: under conservative thresholds, YmaMV-1 carries 41 segregating sites (4.6% of callable sites; nucleotide diversity π = 0.018) and YmaMV-2 carries 59 (8.4%; π = 0.034), with minor alleles at intermediate frequencies (median 0.27–0.29). Both the fixed and the polymorphic variant classes are strongly synonymously biased (0–17% and 10–45% non-synonymous), against the ∼75% expected of substitutions arising from sequencing error or mismapping, establishing the variation as authentic viral sequence diversity under purifying selection.

**Figure 15.**
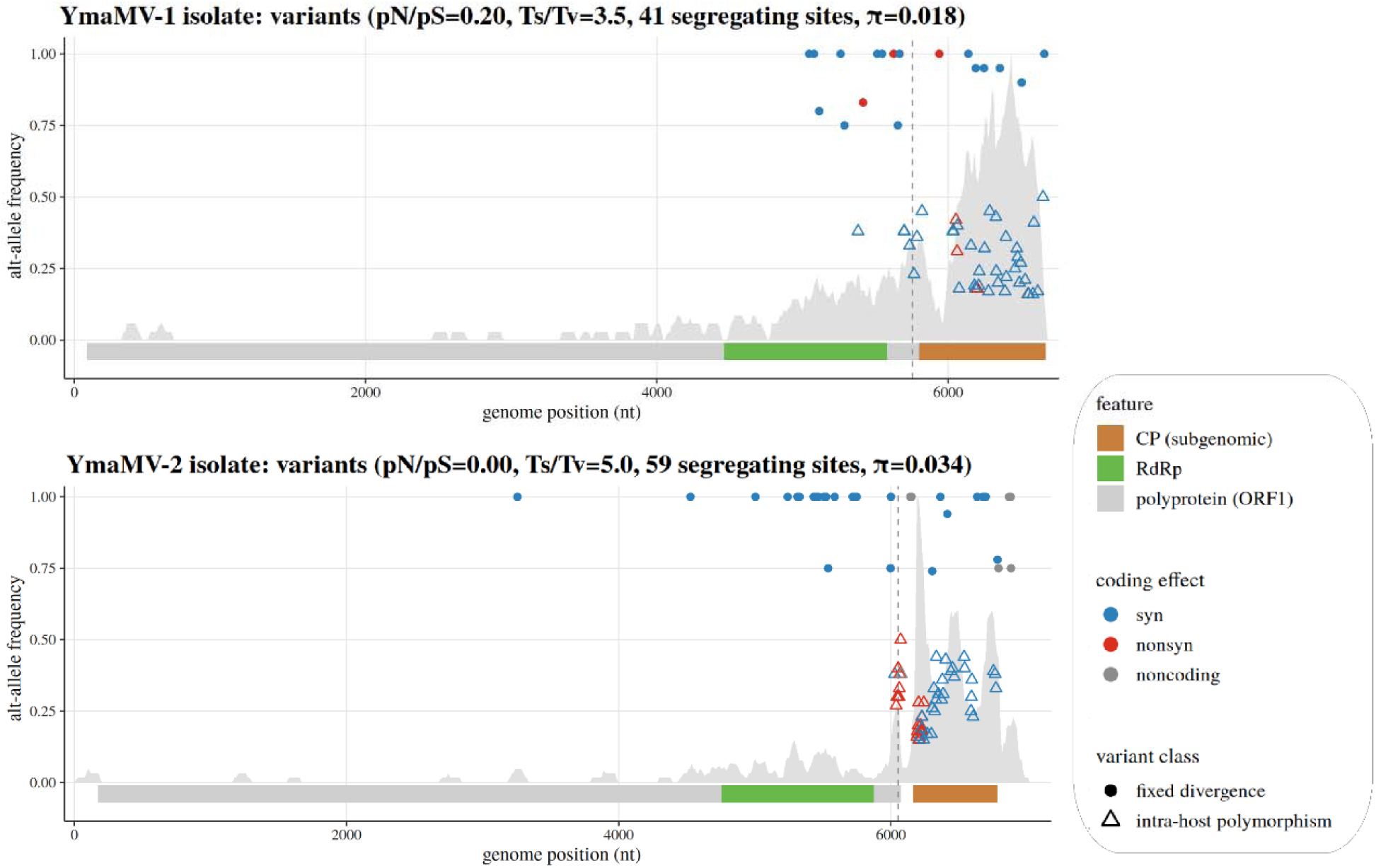
Sequence variation of the SRR3584954 marafivirus isolates. Variant maps for the YmaMV-1 and YmaMV-2 isolates relative to the reference genomes: each variant is positioned by genome coordinate (x) and alternate-allele frequency (y), coloured by coding effect (synonymous, non-synonymous, non-coding) and shaped by class (fixed consensus divergence, filled; intra-host polymorphism, open), over the read-depth and feature tracks. Both variant classes are strongly synonymously biased, indicating authentic, purifying-selected variation.

**Table 4.** Sequence variation of the SRR3584954 marafivirus isolates. Per-isolate summary of callable sites, fixed consensus substitutions with their synonymous and non-synonymous partition and pN/pS ratio, transition/transversion ratio, segregating sites, minor-allele frequency and nucleotide diversity for the YmaMV-1 and YmaMV-2 field isolates. Complete per-variant calls are given in Table S13.

## Discussion

The two marafiviruses and the waikavirus described here are the first positive-sense RNA viruses reported from yerba mate, and they raise the number of viruses known from this crop from four to seven. The four previously described yerba mate viruses span three genome types and four families, a latent dsRNA endornavirus, the first virus reported from this host **[1]**; two cytorhabdoviruses **[2,4]**; and a circular ssDNA virus **[3]**, and each is highly divergent from its nearest relatives; that the three viruses added here are equally divergent indicates that the virome of this host is not a subset of well-characterized crop viruses but a distinct and largely unsampled assemblage. This is the expectation for a native perennial tree only recently domesticated, cultivated in proximity to its wild relatives and to remnant Atlantic Forest, and rarely subjected to virological survey.

The attribution of these viruses to yerba mate rests on the compositional structure of the discovery library rather than on physical linkage, which metagenomics cannot provide. The concern that a co-extracted plant might be the true host is testable through the identity structure of the plant reads, and the test argues against it: the near-absence of non-*Ilex* plant reads above 94% identity, against a dense cloud at 84–85%, is the documented fingerprint of an under-sequenced host whose conserved reads scatter across distant references, a recognized source of false inference in high-throughput virus detection where database completeness and expert interpretation are decisive [**25**,**26**]. That yerba mate is a genuine virus host is supported by the recovery of its ratified cytorhabdovirus at near-identity [**24**], and the exclusively plant-infecting host range of *Tymoviridae* and *Secoviridae* constrains the three novel viruses to a plant in the library; as the only plant present at genuine abundance is *I. paraguariensis*, parsimony assigns them to it, with phylogenetic placement providing the confirmation that composition alone cannot. That an understudied non-model crop should yield three highly divergent novel viruses is unremarkable against current plant-virome surveys, in which deep sequencing of previously unexamined plants routinely uncovers large numbers of novel species and resolves their hosts phylogenetically rather than by abundance [**26**].

The below-ground origin of the discovery sample is reflected in a coherent rhizosphere microbiome that further argues against indiscriminate contamination. The rhizosphere is among the most complex microbiomes known and is actively shaped by the plant through root exudation [**27**, **28**], and the bacterial profile recovered here, Pseudomonadota-led, with a soil long tail and *Bradyrhizobium* nitrogen-fixers, together with a fungal community dominated by the arbuscular-mycorrhizal symbiont *Rhizophagus irregularis* [**29**] and structured into mycorrhizal, pathogenic and endophytic guilds, is the assemblage expected of a root system rather than a stochastic contaminant signal. The families involved are, on reflection, those anticipated in a woody perennial. Both *Tymoviridae* and *Secoviridae* are amply represented in fruit and tree crops, and the waikavirus clade containing YmaWV, camellia virus A, actinidia yellowing virus 1 and persimmon waikavirus [**8**], is composed specifically of viruses of woody perennial hosts. The addition of yerba mate extends this ecologically coherent clade to a South American tree crop and to a new continent, and the depth of divergence separating YmaWV from its nearest relative (38.4% across the polyprotein; 46.6% in the protease–polymerase region) suggests a long, independent evolutionary history within *Ilex* or a related host rather than a recent host jump from one of the sampled perennial crops.

The coat-protein analysis carries the most direct biological implication. Annotated marafivirus coat proteins fall into two length classes, and the two yerba mate viruses initially appeared to represent one each. Both genomes, however, contain in-frame start codons specifying long (∼290-aa) and short (∼207–225-aa) carboxy-co-terminal products, and both therefore encode the CP1 and CP2 species characteristic of the genus. In MRFV, CP2 is translated from the second start codon of the marafibox-directed subgenomic RNA, whereas CP1, distinguished by its N-terminal extension, is dispensable for systemic infection and for the assembly of virus-like particles but is required for transmission by leafhoppers **[5]**. Retention of an intact CP1-like reading frame in both yerba mate marafiviruses is thus consistent with vector transmission of these viruses, and identifies the hemipteran fauna of yerba mate plantations as the natural place to search for a vector. The related waikavirus lineage offers a parallel: the carrot waikavirus most closely allied to the YmaWV clade is phloem-limited and psyllid-transmitted [**8**], and its three coat proteins were resolved experimentally by mass spectrometry, the approach that would likewise settle which coat-protein species are actually produced by the yerba mate viruses, a question that the present, computational evidence can only frame.

The apparent bimodality of coat-protein length in the reference panel is an artefact of which start codon was annotated in each database record, and disappears once the cistrons themselves are examined. Comparative analyses of marafivirus coat proteins drawn from public annotations are therefore liable to recover a spurious architectural dichotomy, and the underlying coding sequence, rather than the annotated product, should be the unit of comparison.

The waikavirus polyprotein illustrates the limits of sequence-based annotation at this depth of divergence. Domain search detects five domains but not the third coat protein, the VPg or the leader, features that are standard in curated waikavirus annotations but that are short, rapidly evolving, or lack dedicated models. Transfer of the curated RTSV mature-peptide map recovers them, and the transfer is corroborated by the coincidence of the independently detectable domains with the transferred peptides, by the mutual superposition of the three coat proteins on the RTSV capsid jelly-roll, and by the exclusive recovery of *Picornavirales* capsid proteins as the closest structural matches to CP3 in the PDB. Structure retains a homology signal well beyond the point at which sequence similarity becomes uninformative, and for divergent viruses it provides the more reliable basis for annotating structural proteins.

The 5′ untranslated region of YmaWV departs from the pattern established in the grass-infecting waikaviruses. In RTSV, an extensive and highly structured 5′ UTR directs cap-independent initiation; the assembled YmaWV 5′ UTR is 167 nt long and folds no more stably than a random sequence of the same composition, and cannot accommodate an element of that kind. Whether this reflects the authentic 5′ terminus or a 5′-truncated assembly cannot be resolved from these data, and 5′ RACE would be required to settle it. Since YmaWV belongs to the woody-perennial clade rather than to the RTSV lineage, the extensive 5′ IRES may be a property of the grass-infecting waikaviruses rather than of the genus as a whole, and the woody-perennial clade may initiate translation by a different route. The 3′ UTR, in contrast, is extensively base-paired, as is common among secovirids. Both inferences are thermodynamic and await translational assay.

Selective constraint is consistent across all three viruses and across three orders of evolutionary distance. Synonymous divergence from the closest classified relatives is saturated, a quantitative expression of the novelty of these viruses, and the reason pairwise dN/dS is reported here only as a limitation, but conservation profiling identifies the RdRp as the most constrained domain in every genome, with accessory and terminal peptides (the waikavirus leader and VPg, the marafivirus protease) the least constrained. Mapped onto the coat-protein structures, the same pattern appears spatially, as a conserved jelly-roll core surrounded by variable, solvent-exposed loops, the surfaces that mediate interaction with the host and, in vector-borne viruses, with the vector. Within a single infected plant, the field isolates of both marafiviruses show the same signature at a far shallower timescale, with pN/pS between 0.00 and 0.20 and a strong synonymous bias among segregating sites. That this variation is authentic rather than technical follows from the bias itself: random sequencing error and mismapping generate approximately three-quarters non-synonymous changes, and cannot produce an excess of synonymous substitutions.

The distribution of YmaWV, recovered from every library of one study and from more than half the runs of a second, conducted by different groups in two provinces two years apart and exclusively in *I. paraguariensis*, establishes it as a widespread, persistent and host-associated virus of this crop rather than an incidental finding, and its presence in both drought-stressed and control plants argues for persistent systemic infection. The recovery from a single library of the waikavirus together with distinct field isolates of both marafiviruses, each segregating as a multi-strain population, further indicates that yerba mate in the field sustains complex viral communities. The persistence of these infections fits the character of the yerba mate virome as a whole: its first-described member is a latent endornavirus **[1]**, a capsid-less, vertically transmitted dsRNA virus that produces no acute phenotype, and the marafiviruses and waikavirus recovered here were likewise obtained from asymptomatic material, so that cryptic, persistent infection rather than overt disease may be the normal state of viruses in this crop. Mixed infection is characteristic of long-lived perennial hosts, which accumulate infections over years, and has consequences that bear directly on a family in which the coat protein determines vector transmission: co-infection creates the conditions for synergism, complementation and heterologous encapsidation, and the co-occurrence of two marafiviruses within one plant provides the opportunity for both. A practical corollary follows from virion architecture: marafivirus and waikavirus particles are both non-enveloped isometric capsids of about 30 nm, and although they differ formally in symmetry, a true T=3 shell of 180 copies of a single coat protein in the marafiviruses, against a pseudo-T=3 shell of 60 copies each of three distinct coat proteins in the waikavirus, this distinction is not resolvable by conventional negative-stain electron microscopy, under which the two would appear as a single indistinguishable population. A mixed infection such as the one recovered here is therefore resolvable in practice only by sequence, which underscores the role of metagenomics in exposing viral communities that particle morphology alone would merge.

The coverage of the marafiviruses in that library also bears on how these viruses are detected. Read depth is continuous but low across the genomic region and rises sharply immediately downstream of the marafibox, resolving the abundant coat-protein subgenomic RNA against the scarcer full-length genomic RNA, and the archive detection is confined to that subgenomic region. Prevalence estimates for viruses with abundant subgenomic RNAs will therefore depend on which portion of the genome is used as the query, and searches directed at 3′ structural genes will be more sensitive than those directed at the replicase.

Several limitations bound these conclusions. The three viruses are described from sequence alone: virion morphology, cytopathology, transmission and pathogenicity remain unexamined, and no association with disease in yerba mate has been established. The inference that both marafiviruses express CP1 and CP2 rests on in-frame start-codon usage and on homology with MRFV, and requires proteomic confirmation. The capsid particles are template-based models rather than experimental structures, and in the waikavirus model the assignment of coat proteins to positions within the protomer is provisional. The absence of an RTSV-type IRES is inferred thermodynamically from an assembled 5′ terminus that, like the termini of any genome assembled from high-throughput sequencing reads, is tentative and may be truncated; the same caveat applies to the absence of a 3′ poly(A) tract and to the detection of a single open reading frame, since the small 3′-proximal ORFs reported in other waikaviruses would fall in the region most vulnerable to truncation. The recombination screen compares each query to the sampled references only: at the level of divergence separating these viruses from their closest relatives it has limited power, and none against unsampled donors, so the absence of detected recombination is not evidence that none occurred. Archive detections are reported as runs, BioSamples and libraries separately because runs from one BioSample are not independent observations; and index hopping between co-multiplexed libraries cannot be formally excluded, although recovery of the same viruses in BioProjects sequenced by different centres argues against it. Per-site conservation measures variability rather than selection, and was not tested against a neutral expectation. Detection in public archives is bounded by what has been sequenced and deposited, and the geographic picture reflects where yerba mate has been sequenced rather than the range of the crop. The variant analysis covers 37–40% of each marafivirus genome at median depths of 16–18×, and the diversity estimates are correspondingly regional. The host attribution is compositional and probabilistic: reference-anchored detection under-counts the most divergent viruses and cannot physically link a virus to a host cell, and definitive host confirmation rests on the phylogenetic placement of the complete genomes reported here.

Yerba mate is subject to poorly characterized decline and chlorosis syndromes, and two of the three previously described viruses of this host were recovered from symptomatic plants [**2, 4**]. Whether any of the viruses reported here contributes to such syndromes will require surveys that pair molecular detection with disease assessment, for which the genomes described here provide the necessary basis. The retention of a CP1-like coat protein in both marafiviruses, together with the leafhopper transmission of MRFV **[5]** and the psyllid transmission of the carrot waikavirus **[8]**, makes identification of the vectors a tractable and consequential next objective.

## Conclusions

We describe two marafiviruses and a highly divergent waikavirus associated with yerba mate, the first positive-sense RNA viruses reported from this crop and, with the previously known endornavirus, cytorhabdoviruses and circular DNA virus, raising its known virome from four viruses to seven. Each represents a new species by the demarcation criteria of its family, none shows evidence of recombination with the references sampled here, and all three are recovered from an asymptomatic, *Ilex*-dominated metagenome in which an ICTV-ratified yerba mate cytorhabdovirus provides an internal positive control and the apparent multi-plant signal is an under-sequenced-host artefact. Both marafiviruses encode CP1- and CP2-like carboxy-co-terminal coat proteins, resolving an apparent architectural dichotomy in the family as an artefact of database annotation; the waikavirus possesses the canonical three-coat-protein architecture while its assembled 5′ terminus carries no counterpart of the large IRES of its grass-infecting relatives. Structural modelling is compatible with T=3 and pseudo-T=3 capsids, and conservation profiling identifies the RdRp as the most constrained domain in all three genomes. Mining of public data establishes the waikavirus as widespread and persistent across the Argentine yerba mate belt, and read-level recovery from one library demonstrates a mixed infection by all three viruses, resolves coat-protein subgenomic RNA as the driver of detection in assembled data, and shows the marafiviruses to circulate as genetically diverse field populations under purifying selection. Together these results substantially expand the virome of an economically important South American crop and provide the sequence, structural and distributional foundation required to assess the epidemiology and impact of its viruses; the retention of a vector-transmission-associated coat protein in both marafiviruses, and the exclusively asymptomatic origin of all three viruses, define the priorities, vector identification and symptom association, for the work that must follow.

## Data availability

The genome sequences of yerba mate-associated marafivirus 1 (YmaMV-1), yerba mate-associated marafivirus 2 (YmaMV-2) and yerba mate-associated waikavirus (YmaWV), together with the partial consensus sequences of the SRR3584954 field isolates, have been deposited in GenBank and are available as Supplementary Material. The viruses were recovered from SRA run SRR24273720 (BioSample SAMN34331872). All other sequence data analysed here are publicly available: BioProjects PRJNA315513 and PRJNA375923 (Ilex paraguariensis transcriptomes) and PRJEB65927 (I. paraguariensis genome assembly). Structural templates are available in the Protein Data Bank under accessions 1AUY and 1NY7, and the annotation reference under RefSeq NC_001632. Supplementary Tables S1–S19 and Supplementary Figures S1–S7 accompany this article. The predicted structure models, the derived data tables underlying every figure, the viral genome and consensus sequences and the Logan query sequences are available as Supplementary Material 1.

## Acknowledgements

Claude (Anthropic; Claude Opus 5.5, 2026) was used, under the direction of the authors, to write and run analysis code, to check internal consistency and the reference list against primary sources, and for language editing. The authors checked all code, results and text and take full responsibility for the content of the article.

## Author contributions

Conceptualization, M.G.; data analysis, A.G.J., C.S., P.M.A, N.B., and H.D.; writing, original draft preparation, H.D.; writing, review and editing, A.G.J., N.B and H.D. All authors have read and agreed to the published version of the manuscript.

## Supplementary tables

Table S1. Catalytic motifs of the marafivirus polyproteins. Table S2. CD-Search conserved domains of the marafivirus polyproteins. Table S3. CD-Search domains (S3a) and catalytic motifs (S3b) of the YmaWV polyprotein. Table S4. Mature-peptide map of YmaWV transferred from rice tungro spherical virus. Table S5. Three-way confirmation of the YmaWV third coat protein: evidence summary (S5a) and Foldseek structural-search hits (S5b). Table S6. Recombination-scan windows for YmaMV-1 (S6) and YmaMV-2 (S6b). Table S7. Recombination-scan windows for YmaWV. Table S8. Waikavirus per-domain conservation (S8) and per-domain pairwise dN/dS documenting synonymous saturation (S8b). Table S9. Marafivirus per-domain conservation. Table S10. Composition and codon-usage metrics for the marafiviruses (S10) and the waikavirus (S10b). Table S11. Relative synonymous codon-usage matrices for the marafiviruses (S11) and the waikavirus (S11b). Table S12. Logan detection of the marafiviruses. Table S13. Complete per-variant calls for the SRR3584954 YmaMV-1 (S13) and YmaMV-2 (S13b) isolates. Table S14. Complete pairwise polyprotein amino-acid identity matrices for the marafivirus (S14) and waikavirus (S14b) sets. Table S15. CZ ID metagenomic profiling summary: per-compartment read and richness totals, and per-taxon assembly and alignment metrics for the 20 best-supported viral taxa. Table S16. Complete Logan detection metadata for the waikavirus and marafivirus searches, including run, BioProject, BioSample, sequencing platform, library strategy, assembly statistics and sampling coordinates. Table S17. Inventory of coding sequences used in the codon-usage analyses, with codon counts, categories and sources. Table S18. Physicochemical properties of the nine annotated marafivirus coat proteins, with accessions. Table S19. Confidence of the predicted structure models: per-model mean and median pLDDT and the proportion of residues below 0.70 and 0.50.

## Supplementary figures

**Figure S1.**
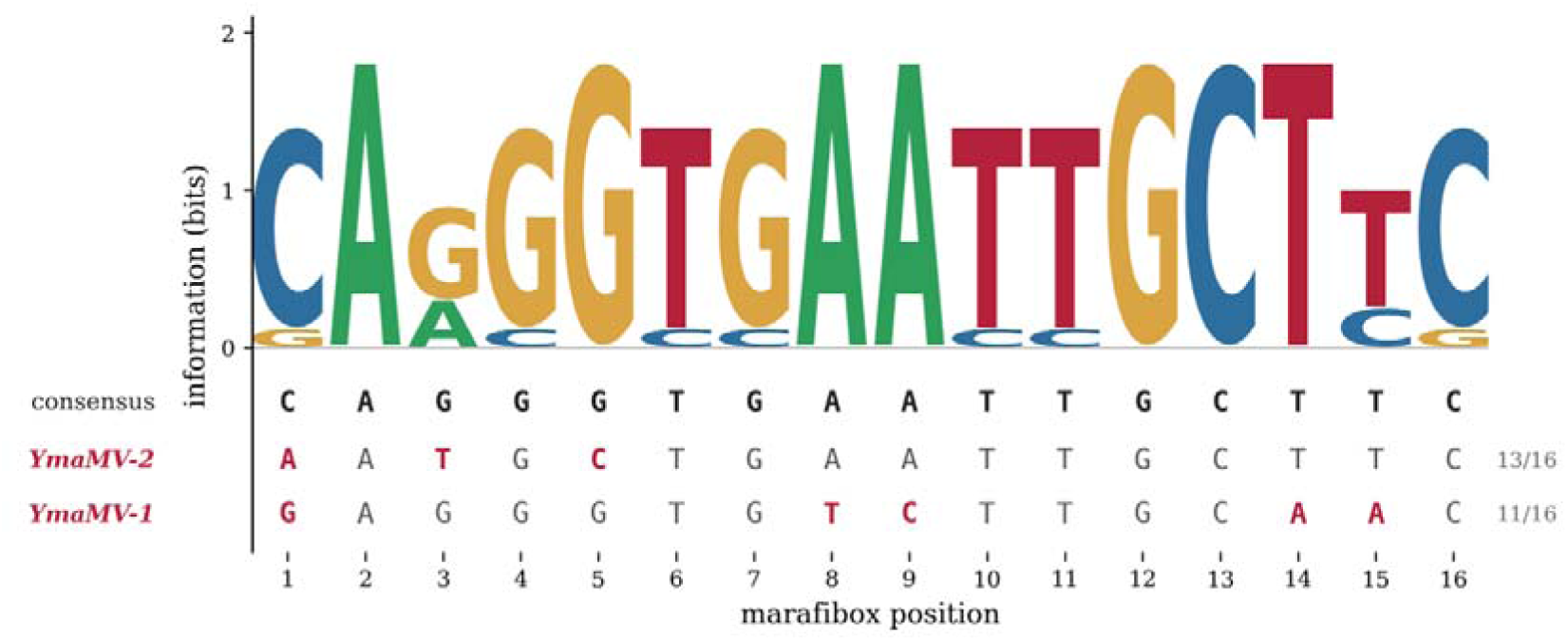
Marafibox sequence logo. Information-content logo of the marafibox subgenomic-RNA promoter across the marafivirus set, including the YmaMV-1 and YmaMV-2 elements.

**Figure S2.**
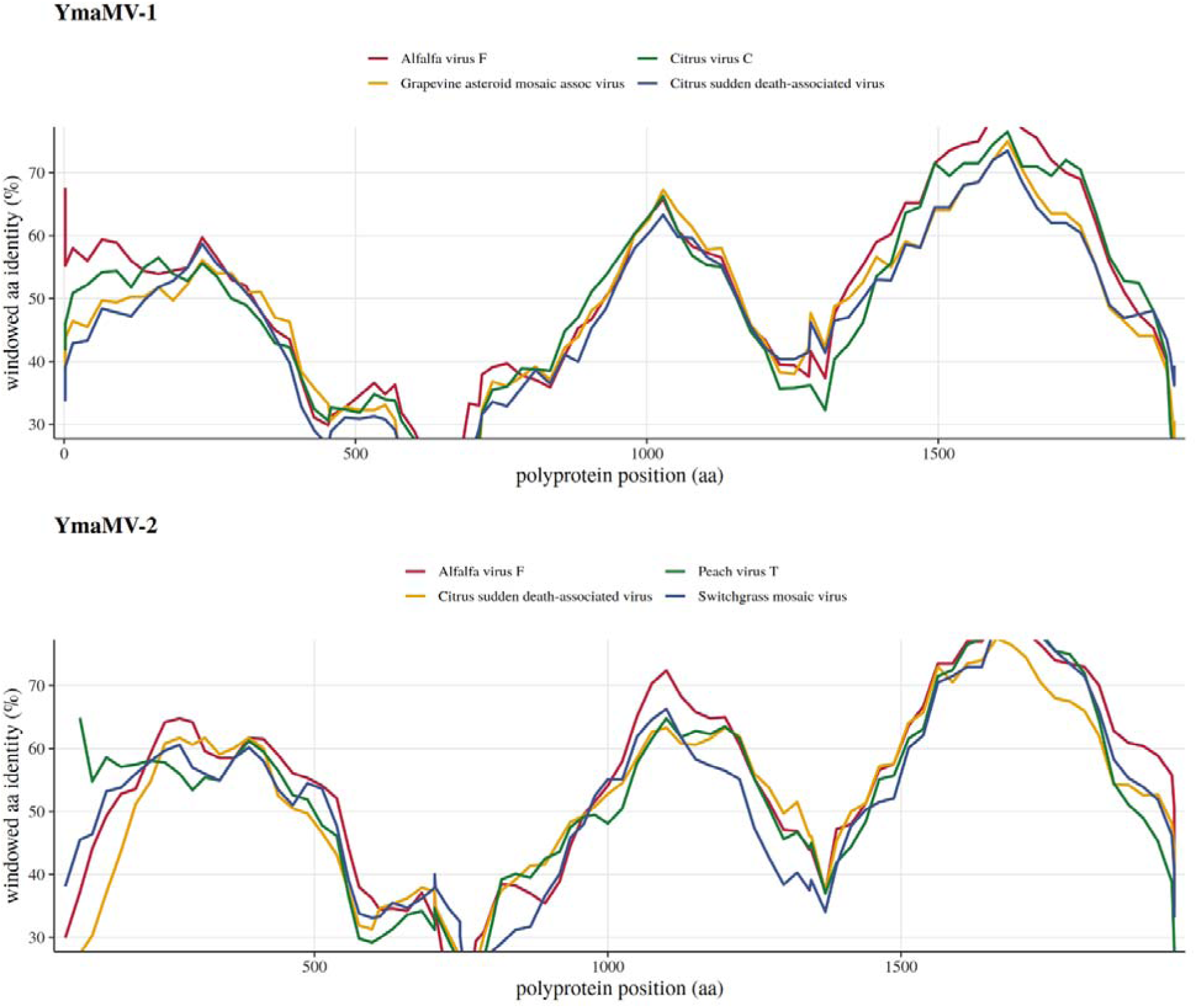
Recombination in the marafiviruses. Sliding-window amino-acid identity of YmaMV-1 and YmaMV-2 to their references across the polyprotein; the best-matching reference is consistent along each genome, with no block-wise switch to a distant donor.

**Figure S3.**
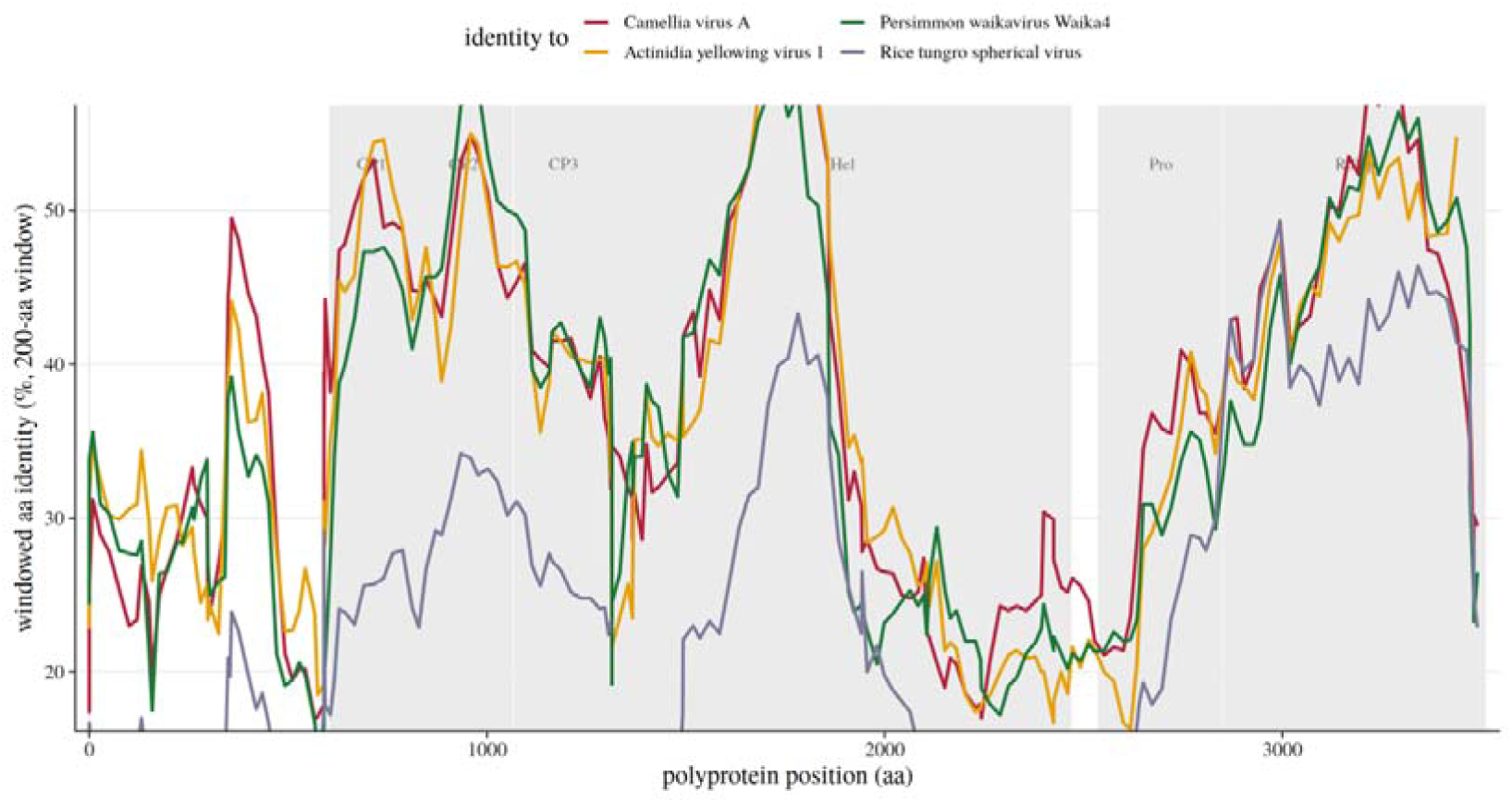
Recombination in the waikavirus. Sliding-window amino-acid identity of YmaWV to reference waikaviruses across the polyprotein, with domains shaded; the best match fluctuates only among the three members of its own clade, with no switch to a distant donor.

**Figure S4.**
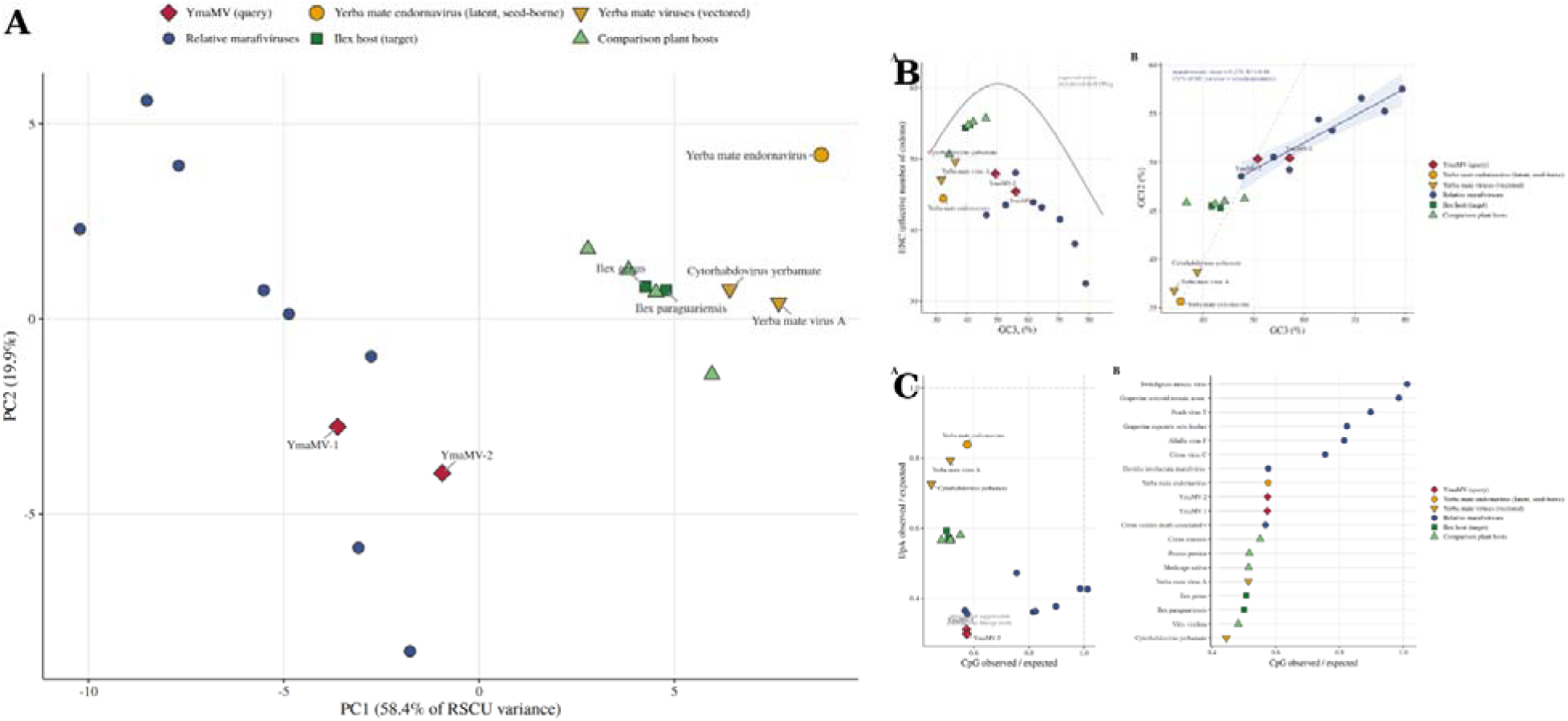
Codon usage and dinucleotide composition of the marafiviruses. (A) Relative synonymous codon usage (PCA); (B) effective number of codons versus GC3s against the Wright neutral curve with the GC12–GC3 regression; (C) CpG/UpA odds ratios; each against host and comparison-host references and the other known yerba mate viruses as calibrators.

**Figure S5.**
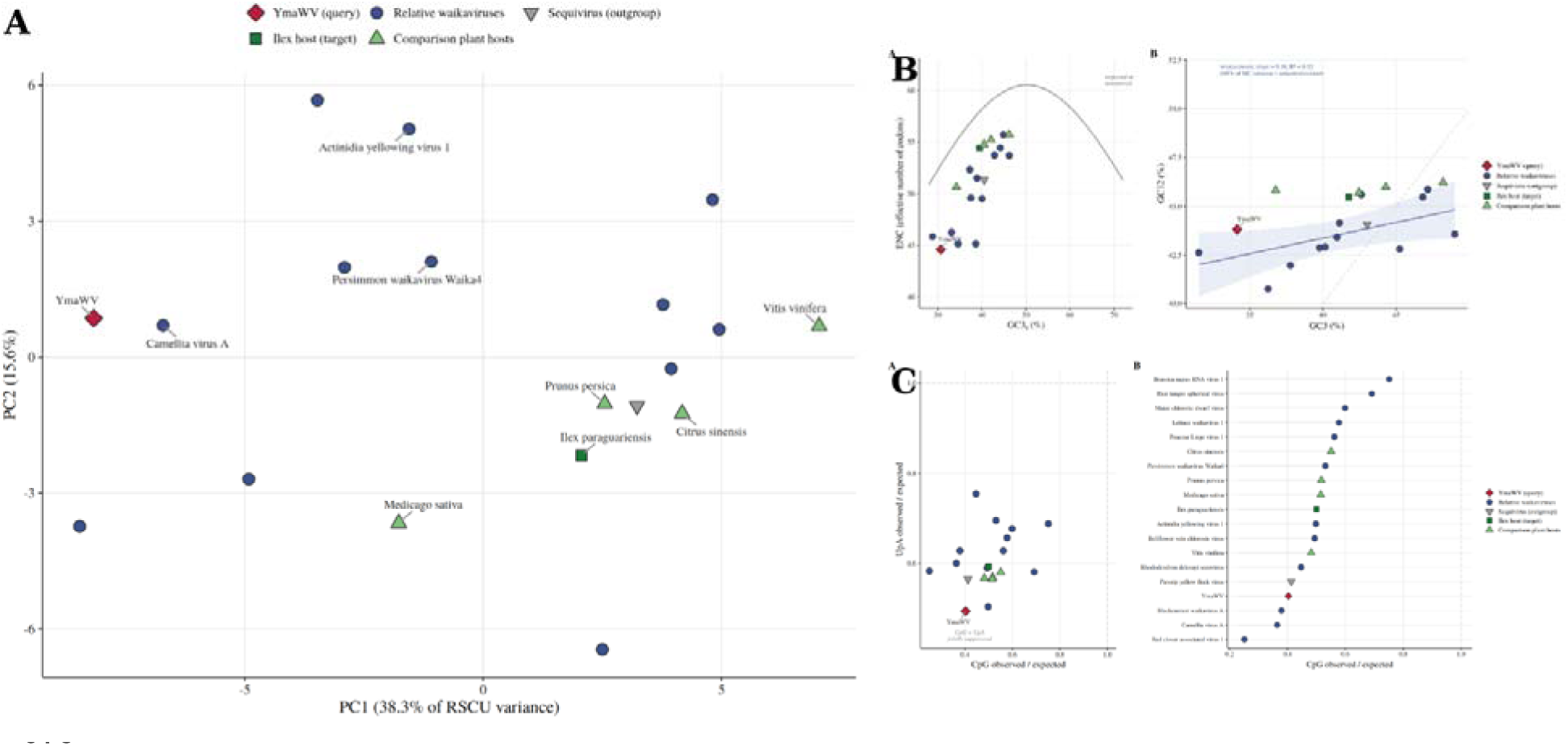
Codon usage and dinucleotide composition of the waikavirus. (A) Relative synonymous codon usage (PCA); (B) effective number of codons versus GC3s against the Wright neutral curve with the GC12–GC3 regression; (C) CpG/UpA odds ratios; each against host and comparison-host references.

**Figure S6.**
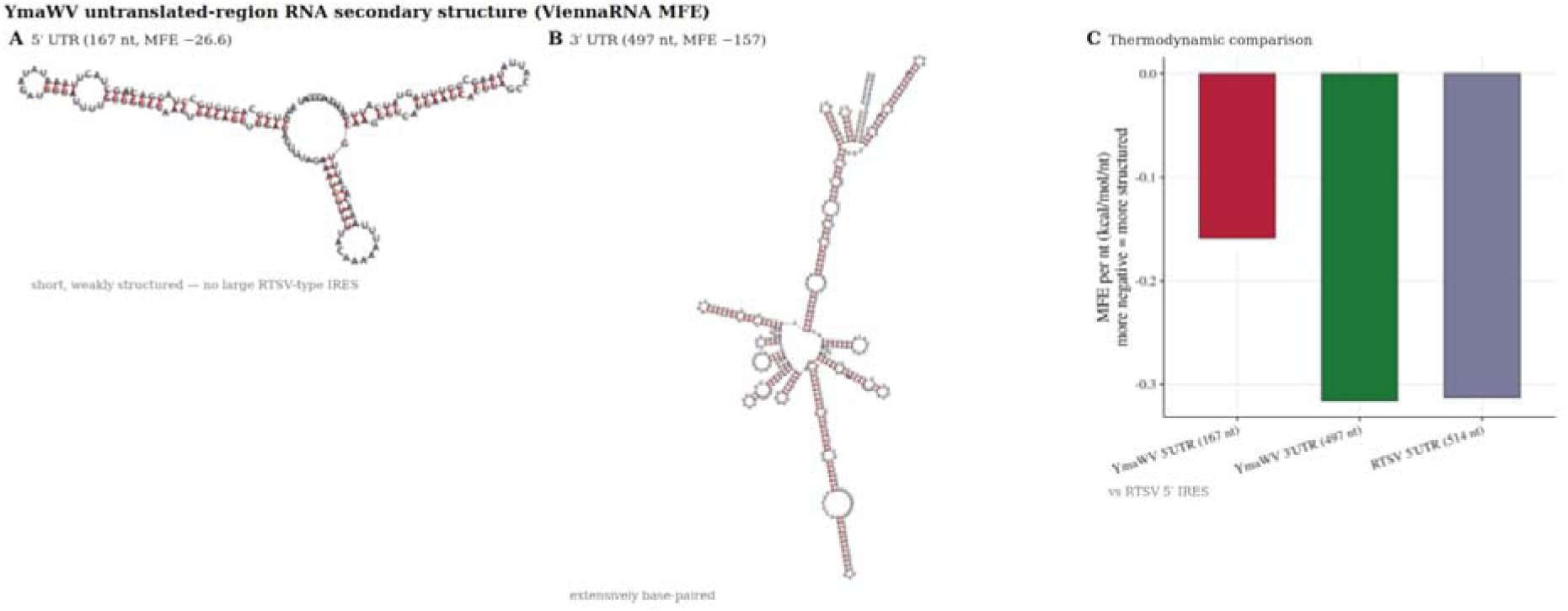
RNA secondary structure of the waikavirus untranslated regions. ViennaRNA minimum-free-energy structures of the YmaWV 5′ UTR (A) and 3′ UTR (B) with a thermodynamic comparison to the RTSV 5′ IRES (C); the YmaWV 5′ UTR is short and only weakly structured, whereas the 3′ UTR is extensively base-paired.

**Figure S7.**
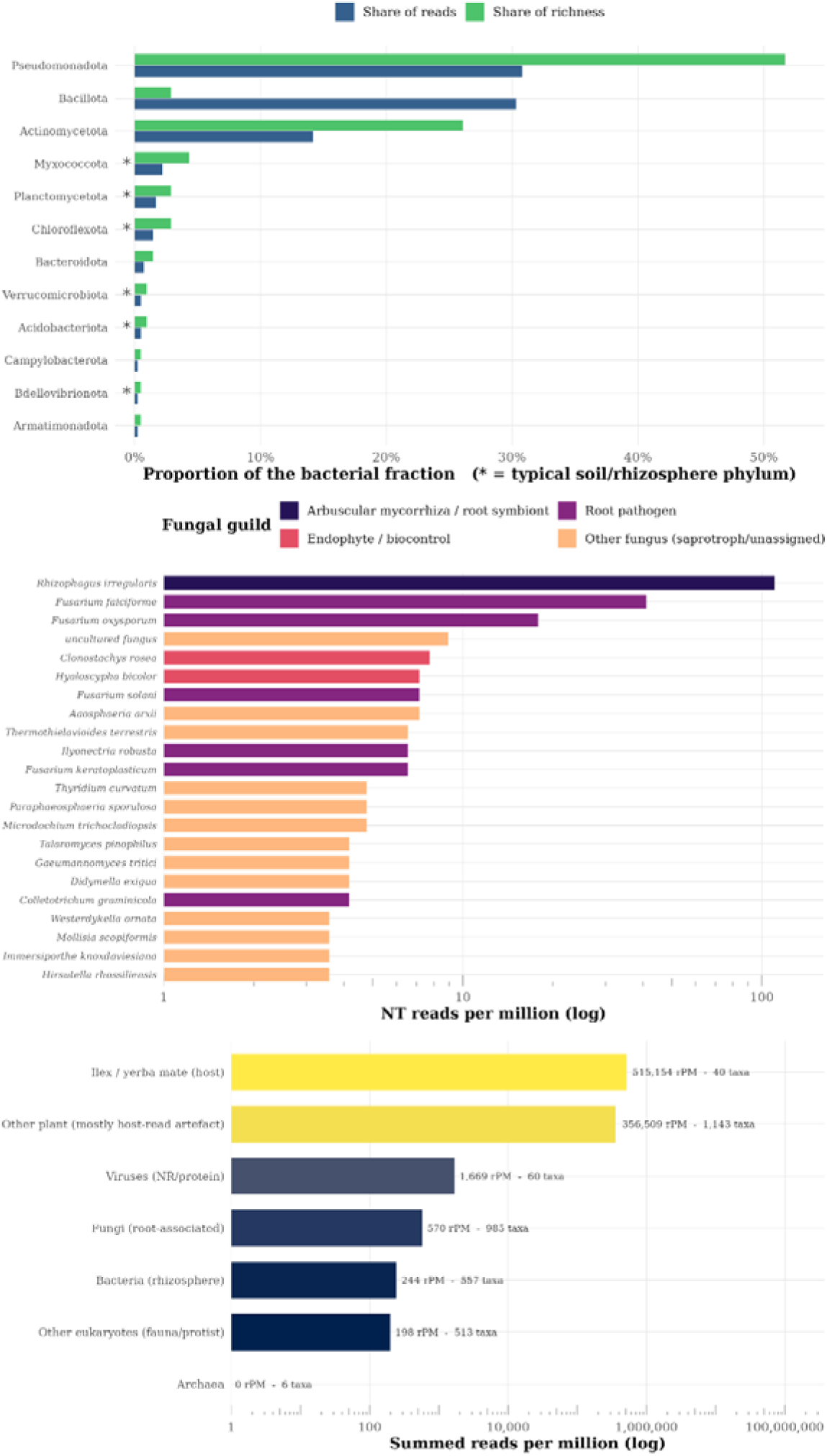
Root microbiome of the discovery library. (**A**) Bacterial community: share of reads and of richness for the most speciose phyla, with typical soil/rhizosphere phyla marked. (**B**) Fungal community by functional guild (arbuscular mycorrhiza/root symbiont, root pathogen, endophyte/biocontrol, other), dominated by *Rhizophagus irregularis*. (**C**) Sample composition overview: summed reads per million and taxon richness for each compartment (*Ilex* host, other plant, viruses, root fungi, rhizosphere bacteria, other eukaryotes, archaea).

